# Riemannian Deep Computational Anatomy via Multiview Injective Principal Component Flows

**DOI:** 10.64898/2026.12.28.777208

**Authors:** Nicholas J. Tustison, Brian B. Avants, Philip A. Cook, James C. Gee, James R. Stone

## Abstract

Deep Computational Anatomy (DCA) describes anatomical variation with learned probabilistic latent coordinates, but in existing flow-based DCA models these coordinates are neither ordered nor orthogonal in image space. We present a Riemannian multiview framework in which injective principal component flows turn the latent space of 3D autoencoders into ordered, nearly orthogonal, nonlinear axes called principal contours. An exact pullback metric defines orthogonality in image space, and a Gaussian copula links the flows of different modalities. We evaluated the framework on whole-brain T1, FLAIR, and FA images (DLBS; 951 visits, 463 participants) and T1- and T2-weighted medial temporal lobe images (OASIS-3; 4, 766 pairs, 1, 238 participants). To isolate the contribution of the flow, we compared it with principal components of the same autoencoder latent space. In held-out OASIS-3 participants, the flow divided real image change between visits among its axes with 24% (T1) and 34% (T2) less overlap, and the parts added up to the total change with 21% and 37% less error. In the same cohort, the flow roughly halved non-orthogonality in image space. In held-out DLBS participants, shifts along the T1 aging contour correlated more strongly with follow-up time (|*ρ*| = 0.40 vs. 0.21). Although no labels were used in training, one leading contour per modality correlated with age in held-out OASIS-3 participants (|*ρ*| = 0.45–0.55 over three trainings). Training the flows jointly improved cross-modal retrieval over training them separately. The flow did not improve imputation or retrieval over the autoencoder with a joint Gaussian, so its value lies in the axes that describe anatomical change rather than in prediction. Code is available in `ANTsNormalizingFlows` and `ANTsTorch`.

## 1 Introduction

Computational anatomy provides a mathematical foundation for characterizing neuroanatomical variation across populations and over time through smooth diffeomorphic mappings, population atlas construction, and deformation-based morphometry [1, 2, 3, 4, 5, 6]. Classical manifold statistics extend these ideas to nonlinear geometric spaces through intrinsic Fréchet means, tangent-space statistics, and principal geodesic analysis [7, 8, 9]. Registration-based frameworks remain essential whenever explicit pointwise spatial correspondence or localized deformation fields are the primary objects of study. A complementary objective is to represent joint variation in shape and image intensity [10] within a learned probabilistic coordinate system [11] in which average anatomies, missing modalities, and changes over time can all be computed in the latent space. We call this approach *Deep Computational Anatomy* (DCA) [12].

Ideally, such a coordinate system would be compact enough for full-resolution 3D images, have axes that can be interpreted, relate the different modalities of the same participant, and measure distances in terms of image change. To our knowledge, no single existing approach for 3D neuroimaging provides all four. Here, we introduce *Riemannian Multiview Injective Principal Component Flows*, which combine a compact nonlinear representation of each modality, ordered and nearly orthogonal axes, a joint probability distribution across modalities, and a metric derived from the images themselves. The next four sections explain these ingredients in turn, together with the work on which they build, and Section 1.5 summarizes our contributions.

### 1.1 From Linear PCA to Injective Principal Component Flows

The model used in this work, the injective principal component flow (iPCF) [13], is easiest to understand by starting from linear principal component analysis (PCA) and adding one component at a time. PCA can be used to describe an image as

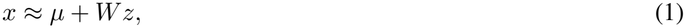

where *µ* is the mean image, the columns of *W* are the principal axes, and *z* is the latent vector, whose elements are the coordinates of the image along these axes (principal component scores). The dimensionality of *z* is typically much smaller than the number of voxels in *x*. This approach provides three advantages simultaneously: 1) a subspace that summarizes the images, 2) orthogonal axes within that subspace, and 3) an ordering for those axes. A Gaussian density also follows directly [14]. A potential limitation of this approach for complex data is that the subspace is flat, so navigating along an axis has the same effect regardless of the starting anatomy. For example, an axis describing ventricular enlargement changes the same voxels by the same amounts whether the ventricles are small or large.

#### From PCA to an autoencoder: a curved space, but no meaningful axes

A convolutional autoencoder [15, 16] replaces the linear mapping *Wz* of Eq. (1) with a nonlinear decoder. The space becomes curved, and the effect of a coordinate can depend on the starting anatomy. However, the axes lose their meaning. Even a linear autoencoder trained with squared error recovers the principal subspace only up to an invertible linear change of coordinates [17]. The same problem is greater for a nonlinear autoencoder. If the encoder applies any smooth invertible transformation *φ* to the latent vector and the decoder first applies its inverse *φ*^−1^, the two cancel and the reconstructions are exactly the same. Reconstruction error alone therefore cannot determine the order, scale, or probability of the individual coordinates.

#### From an autoencoder to iPCF: a curved space with meaningful axes

iPCF keeps the curved space and restores what was lost. The pullback metric [18], computed from the derivatives of the decoder, adds scale by measuring how much the image changes along each latent direction. A Gaussian over the latent vectors adds probability, which is sufficient for templates of the average anatomy. The last component is a normalizing flow, an invertible neural network that encodes the bijective transformation between a complex distribution and a user-specified distribution (typically Gaussian) [19, 20]. In the iPCF extension, the flow is also trained so that its axes, called *principal contours*, are nearly orthogonal in image space [13]. These curved axes can then be ranked by how strongly they change the image. iPCF is therefore a curved counterpart of PCA. If the decoder and the flow were linear, with the manifold equal to the principal subspace and Gaussian latent vectors, a perfect orthogonality constraint would recover the principal axes, scaled by their standard deviations and in the usual order. The flow only changes the coordinates on the manifold, so it cannot improve the reconstructions of the autoencoder. Its value is determined by the density and the axes that it provides. Orthogonality narrows the choice of axes but does not make it unique, so contours can vary between trainings. Finally, PCA has a closed-form solution, whereas neural networks have many more parameters and need sufficient images to generalize. A curved space is therefore not guaranteed to represent unseen images better than a flat one, which we test directly (Section 3.3.2).

### 1.2 From Bijective to Injective Flows

In iPCF, the flow provides both a density for the latent vectors and an invertible change of coordinates that defines the axes. Other deep generative models also learn complex distributions, but they do not directly offer both properties. Generative adversarial networks define implicit densities without tractable likelihoods or explicit encoders [21], variational autoencoders optimize an approximate evidence lower bound [22], and diffusion or score-based models typically require iterative stochastic or ordinary differential equation solvers for sampling [23, 24, 25]. Normalizing flows instead provide exact likelihoods and explicit invertibility [20, 19]. In neuroimaging, they have been used for bidirectional age-conditioned synthesis [11] and for translation between modalities with coupled Glow architectures (*Dual-Glow*) [26]. Related flow-based priors support many-to-many mappings between domains outside medical imaging [27].

Our earlier *Latent-Aligned Multiview Normalizing* (LAMNr) flows [12] implemented DCA with a separate bijective flow for each view, using Glow [28] for images and RealNVP [29] for tabular data. They demonstrated population templates, cross-modal imputation, and longitudinal trajectories. For images, a bijective flow gives one latent vector with as many coordinates as voxels (*D* ~ 10^5^–10^7^). No information is lost, but this property has three costs. First, keeping every voxel through every layer uses a lot of GPU memory, so whole-brain 3D images must be downsampled to fit on current GPUs. Second, bijective flows respond more to local pixel statistics than to overall anatomy [30], and they do not separate smooth anatomical variation from fine or atypical detail. Third, many different latent coordinate systems give the same likelihood, so the coordinates are neither ordered nor orthogonal in image space.

*Injective* flows avoid the first two costs by mapping a compact *d*-dimensional latent space (*d* ≪ *D*) onto an embedded manifold ℳ = *g*(ℝ^*d*^) ⊂ℝ^*D*^ equipped with a tractable manifold density [31, 32]. What the manifold cannot represent is not discarded but measured separately, as a reconstruction residual. The iPCF described in Section 1.1 belongs to this family and addresses the third cost by adding order and orthogonality [13]. Computing this orthogonality directly is too expensive for large 3D networks with standard methods. We therefore train the manifold and the flow in two stages, so that the flow operates only on the latent vectors (Section 2.1).

### 1.3 Linking Several Views

In the context of multiview learning [33], the methods described previously are aimed at individual data modalities, or views. They do not model the relationships between the views. We consider the following three approaches to linking multiple views.

#### A joint Gaussian fitted after training

The classical linear approach is canonical correlation analysis (CCA), which finds the most strongly correlated directions between two sets of variables [34, 35]. Extensions to three or more views must combine several pairwise correlations into a single criterion, and different choices give different solutions [36]. Later versions add regularization [37] or sparse, interpretable projections for biomedical data [38], and nonlinear versions replace the linear projections with neural networks, for two views [39] or more [40]. A joint Gaussian over the coordinates of all views avoids choosing one criterion, because it keeps every pairwise relationship. For any two views, once each has been whitened, the singular values of the block that links them are their canonical correlations. Such a Gaussian can be fitted to PCA scores, to autoencoder latent vectors, or to flows trained separately for each view, and it is enough to impute a missing modality. However, the axes of each view are fixed before the link is estimated.

#### Latent alignment during training

LAMNr flows [12] instead added an auxiliary objective that encourages the latent vectors of the same participant to agree, or at least to be statistically dependent, across views. Pearson correlation rewards linear correlation between matching coordinates. Barlow Twins [41] also does so, while reducing the correlation between different coordinates. VICReg [42] brings paired latent vectors together, preserves the variance of each coordinate, and reduces redundancy between coordinates. InfoNCE [43] asks each latent vector to identify its partner among those of other participants. The Hilbert–Schmidt independence criterion (HSIC) [44] measures dependence with kernels and can therefore capture nonlinear relationships. VICReg was the main objective for images and was also used in our related work on gait video, which included iPCF [45].

Latent alignment has clear strengths. It does not require a joint covariance matrix over all coordinates, so it can be applied to very high-dimensional latent spaces. Some objectives, such as InfoNCE and HSIC, are not limited to linear dependence, and InfoNCE directly favors matching scans of the same participant. Its first weakness is that agreement is not always desirable. A white matter lesion may be conspicuous on `FLAIR` and subtle on `T1`, and contrastive objectives favor information that is shared between views over information that is unique to one [46]. In a bijective flow, alignment cannot erase this unique information, but it still acts on the coordinates that represent it. Second, the alignment terms must be weighted against the likelihood. Third, they do not define the distribution of one view given another, so imputation requires a separate model fitted afterwards.

#### A joint density learned during training

The approach used here is a Gaussian copula, a joint distribution that keeps the distribution of each view separate from the dependence between views [47]. It uses the same whitened blocks as the joint Gaussian above but estimates them while the flows are trained, so the information shared between modalities can also shape the axes. It is to generalized (multiview) CCA what iPCF is to PCA: the correlations are still linear, but between curved coordinates. The link becomes part of the likelihood, with no separate alignment loss to weight. Views may be only partly related, so each can keep information that the others lack. The distribution of any missing view given any observed subset follows in closed form, with its uncertainty and without retraining. Because only the latent vectors are coupled, the views may also differ in dimension, which in principle allows images to be combined with tabular data.

These benefits also have a price. A Gaussian copula describes only linear correlations between latent coordinates and can miss more complex dependence. It also requires a covariance matrix over the coordinates of all views, estimated from paired scans. This is not practical at full rank with one coordinate per voxel, and LAMNr flows used a low-rank approximation. In contrast, it is practical with the 32 to 64 coordinates per view of an injective flow, with optional shrinkage to stabilize the estimate. The joint density is thus a natural companion to the injective approach. Learning the link during training need not predict a missing modality better than a joint Gaussian fitted afterwards, so we compare the two. We do not compare the copula directly with the alignment objectives above, although implementations are available in `ANTsTorch` and `ANTsNormalizingFlows`.

#### Other multimodal approaches

Multimodal medical image learning also includes architectures that separate shared from modality-specific information [48] and networks that combine features from incomplete sets of MRI modalities [49, 50]. Many of the first group rely on variational autoencoders or adversarial decoders, whose latent spaces lack exact manifold likelihoods and explicit orthogonality in image space. Joint-embedding predictive architectures [51], including recent variants for structural brain MRI [52], learn by predicting latent representations rather than reconstructing images. They do not by themselves provide a decoder, a normalized density, or an explicit image-space geometry.

### 1.4 Geometry of the Learned Manifold

A curved space also changes what is meant by a distance or a path between two images. Linear interpolation (LERP) is the simplest path between two latent vectors, but under a high-dimensional Gaussian prior its midpoints have atypically small norms. White [53] therefore proposed spherical linear interpolation (SLERP), which stays closer to the prior. SLERP is motivated by the prior, however, and not by the geometry that the decoder induces in image space. That geometry is described by the pullback metric. Each smooth nonlinear decoder 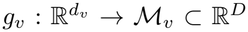 pulls the image-space inner product back onto a position-dependent Riemannian metric tensor 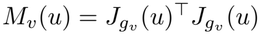 [18]. Under this metric, neither LERP nor SLERP generally traces a true geodesic, and methods for computing geodesics have been developed [54, 55]. Shao et al. [55] also found that learned image manifolds can be nearly flat, in which case linear paths approximate geodesics well. How much geodesics improve on simpler paths is therefore an empirical question, which we address by comparing them with both LERP and SLERP. In neuroimaging, Chadebec et al. [56] learned a Riemannian metric on the latent space of a variational autoencoder to augment small MRI datasets. In our framework, the metric is not learned separately but follows directly from the decoder.

We call the framework *Riemannian* because this one metric determines the density on the manifold, the orthogonality and order of the contours, and the geodesics. The same matrix appears in principal component flows [13], where it defines the density and the orthogonality of the contours but is not interpreted as a metric. It measures change in image intensity and is distinct from the Riemannian metrics on diffeomorphisms used in registration-based computational anatomy [3, 2].

### 1.5 Contributions

This work makes the following contributions:

1. *iPCF for full-volume 3D MRI*. We extend iPCF [13] to volumetric medical images with a two-stage formulation that computes the pullback metric exactly and keeps the contours nearly orthogonal in image space.
2. *Multiview coupling through a joint density*. The flows of all modalities are trained together under a Gaussian copula, which replaces the separate alignment objectives of LAMNr flows.
3. *Five operations for DCA*. The framework provides (i) templates of the average anatomy, either for the whole population or for a given age or clinical status; (ii) imputation of a missing modality, with a voxelwise uncertainty map; (iii) principal contours, learned without labels, with maps showing where the image changes along each one; (iv) geodesics between two scans; and (v) distances that measure how far a scan lies from the population average and how much a person changes over time, separating change that the model captures from anatomy that it cannot reconstruct.
4. *A test of what the flow adds to the autoencoder*. We introduce measures of how well the image change between two visits can be divided among latent axes, and show in held-out participants that the axes of iPCF overlap less than those of the same autoencoder without a flow (Section 3.1).

Although the framework is not specific to neuroimaging, we evaluate it here in two complementary cohorts of 3D brain MRI. The first is whole-brain three-view adult lifespan MRI (`T1`, `FLAIR`, and diffusion `FA`) from the Dallas Lifespan Brain Study (DLBS; 951 longitudinal visits across 463 participants aged 21–97 years) [57]. It tests whole-brain scaling, three-view coupling, contours associated with sex and age, and longitudinal aging. The second is longitudinal bilateral T1-weighted and T2-weighted medial temporal lobe (MTL) MRI from OASIS-3 (4, 766 pairs across 1, 238 participants) [58], with comparison to FreeSurfer regional volumetry [59, 60]. All methods are implemented as modular open-source components within `ANTsNormalizingFlows` and `ANTsTorch` in the ANTsX ecosystem [61, 62].

## 2 Methods

### 2.1 Two-Stage 3D Injective Principal Component Flows

Consider a cohort of *N* anatomical observations observed across *V* imaging modalities (i.e., views), 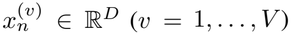. Rather than mapping directly between ℝ^*D*^ and a *D*-dimensional latent space as in full-dimensional bijective flows, our iPCF formulation models each view *v* on a smooth *d*-dimensional embedded submanifold ℳ_*v*_ = *g*_*v*_(ℝ^*d*^) ⊂ ℝ^*D*^ with *d* ≪ *D* (Figure 1). We call ℝ^*D*^ the image space, or ambient space. Stage 1 learns this manifold and its metric for each view, and Stage 2 trains the flows of all views together. The two stages are trained separately because the manifold likelihood contains the volume term 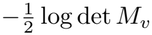 (Eq. (6)), which joint optimization could increase simply by contracting the decoder, at the expense of reconstruction. Learning the manifold first and the density second removes this incentive [31] and also avoids the manifold overfitting that can affect likelihood models of data concentrated near a low-dimensional set [63].

**Figure 1:**
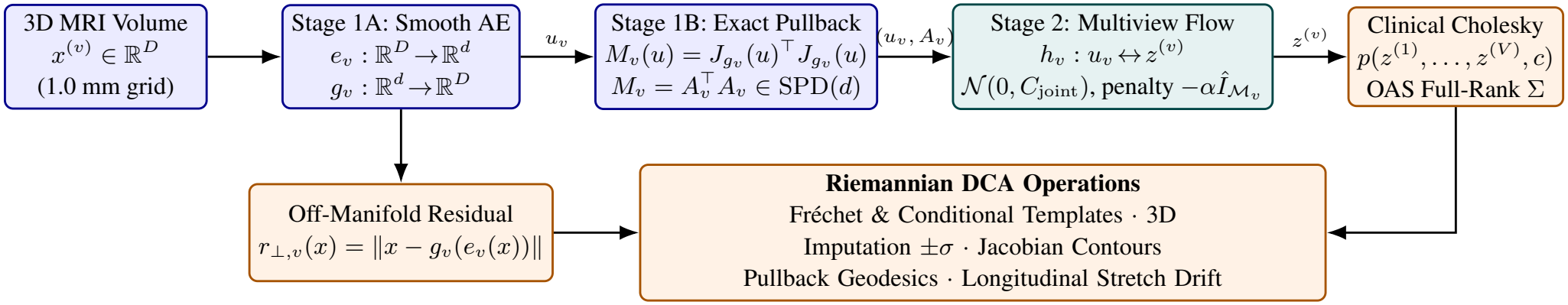
Two-stage Riemannian multiview injective Principal Component Flow (iPCF) architecture for Deep Computational Anatomy. Stage 1A embeds each 3D modality onto a smooth *d*-dimensional manifold with an explicit off-manifold residual *r*_⊥,*v*_. Stage 1B computes the exact ambient pullback metric 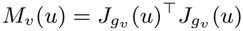. Stage 2 trains bijective neural spline flows across all *V* views jointly under an exact block-whitened Gaussian copula prior on the product manifold ℳ_1_ *×* … *×* ℳ_*V*_ with per-view ambient orthogonality regularization. Compact orthogonalized latent vectors *z*^(*v*)^ and clinical covariates *c* are further coupled via full-rank Cholesky Gaussian conditioning.

#### 2.1.1 Stage 1A: Smooth Per-Sample 3D Autoencoder and Residual Decomposition

Exact differential-geometric analysis requires the decoder *g*_*v*_ : ℝ^*d*^ → ℝ^*D*^ to be smooth (*C*^∞^) and strictly independent across batch samples so that the Jacobian 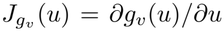 is well-defined pointwise. We therefore design our convolutional autoencoder with four structural constraints: (i) Group Normalization [64] rather than Batch Normalization to eliminate cross-sample coupling; (ii) smooth SiLU activations, trilinear upsampling, and a Sigmoid output layer; (iii) no skip connections bypassing the *d*-dimensional bottleneck *u* = *e*_*v*_(*x*) ∈ ℝ^*d*^; and (iv) a smooth full-resolution 3 × 3 × 3 residual refinement block following the final trilinear upsampling layer so that the decoder preserves spatial frequencies of the 1.0 mm grid rather than being limited by trilinear interpolation from coarse feature maps.

The encoder *e*_*v*_ downsamples the 3D input across *L* ∈ {3, 4} residual levels [65] and projects the bottleneck tensor linearly to *u* ∈ ℝ^*d*^; the decoder *g*_*v*_ mirrors this hierarchy symmetrically. Stage 1A minimizes a sharpness-preserving smooth reconstruction objective,

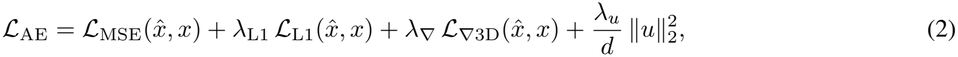

where 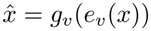 and ℒ_∇3D_ denotes the mean *L*_1_ difference between finite spatial gradients along the three anatomical axes. The *L*_1_ [66] and gradient-difference [67] terms are intended to limit the blurring associated with the mean squared error alone, and the penalty on *u* regularizes the latent vectors as in deterministic autoencoders [68]. In DLBS, the MSE and *L*_1_ terms were the average of the whole-volume error and the error within the brain mask. An exponential moving average (EMA) of the autoencoder weights [69] is maintained for evaluation and Stage 1B geometry extraction. All models were trained with on-the-fly data augmentation [70], whose amplitude decreased following a cosine schedule, originally proposed for learning rates [71], and was zero for the final 30% of epochs to preserve spatial sharpness. The checkpoint with the highest validation *R*^2^ was retained: epochs 120, 150, and 200 of 200 for `T1`, `FLAIR`, and `FA` in DLBS, and epoch 30 of 160 for both views in OASIS-3. For `T1` in DLBS and both views in OASIS-3, this checkpoint preceded the final phase without augmentation.

Crucially, because *g*_*v*_ maps into a *d*-dimensional manifold ℳ_*v*_ ⊂ ℝ^*D*^, every observation *x* admits an explicit geometric decomposition into its on-manifold projection 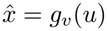 and its off-manifold reconstruction residual,

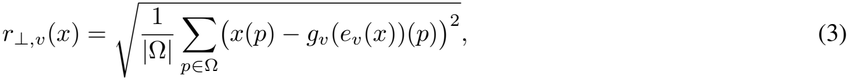

evaluated over the image domain Ω (or brain mask when applicable). While *u* captures smooth macro-anatomical variation along ℳ_*v*_, *r*_⊥,*v*_(*x*) quantifies fine-scale or atypical structural deviation not captured by the learned manifold. Reconstruction error has previously been used to measure departure from a learned manifold [31] and to detect abnormal anatomy in brain MRI [72]. The encoder is trained for reconstruction, but it is not guaranteed to find the point of ℳ_*v*_ that is closest to *x*. The residual *r*_⊥,*v*_(*x*) is therefore an upper bound on the (root-mean-square) distance from *x* to ℳ_*v*_. In PCA, by contrast, the residual is the exact orthogonal distance to the subspace.

#### 2.1.2 Stage 1B: Exact 3D Ambient Pullback Metric

After training, the decoder *g*_*v*_ is fixed. A small step *δ* in the latent space changes the image by approximately 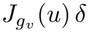, where the Jacobian 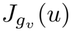 contains the derivative of every voxel with respect to every latent coordinate. The squared size of this change is *δ*^⊤^*M*_*v*_(*u*) *δ*, with

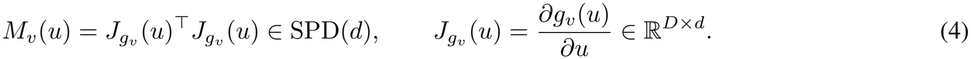

The matrix *M*_*v*_(*u*) is the pullback metric [18]. It measures, from within the latent space, how much the image changes in each direction. It is symmetric and positive definite (SPD), and it varies with *u* because the manifold is curved.

We compute the Jacobian exactly, one column at a time, with forward-mode automatic differentiation [73, 74]. Peak GPU memory therefore does not grow with *d*. The eigenvalues *λ*_1_, …, *λ*_*d*_ and eigenvectors *Q* of *M*_*v*_(*u*) then provide three quantities:

- the factor 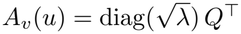, which satisfies 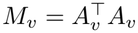, and its inverse, both used to train the flow;
- the log-determinant log det *M*_*v*_(*u*) = ∑_*k*_ log *λ*_*k*_, which measures how much the decoder expands or compresses volume and enters the likelihood [31, 32]; and
- the condition number *κ*(*M*_*v*_) = *λ*_max_*/λ*_min_, which compares the directions of largest and smallest image change. For numerical stability, eigenvalues smaller than 10^−6^ times the largest one are raised to that value.

#### 2.1.3 Stage 2: Riemannian Neural Spline Principal Component Flow

Stage 2 learns the axes. For each view, a neural spline flow *h*_*v*_ [75] transforms the latent vector *u* into new coordinates *z* = *h*_*v*_(*u*) with a standard Gaussian prior *p*_*Z*_ = *N*(0, *I*_*d*_). The flow includes a fixed random rotation, so that it does not favor the original axes of *u*. Because *h*_*v*_ is invertible, any *z* can be decoded into an image:

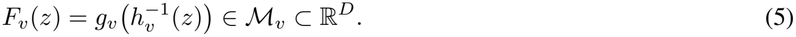

Following [13], the flow is trained with two terms: a likelihood and an orthogonality penalty.

##### Likelihood

Let 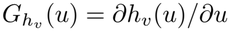 be the *d* × *d* Jacobian of the flow. The log-density of an image on the manifold is

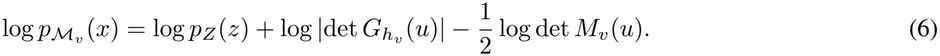

The first term is the prior. The other two account for the change of volume caused by the flow and by the decoder.

#### Orthogonality penalty

Changing one coordinate *z*_*k*_ changes the image in the direction *∂F*_*v*_*/∂z*_*k*_. The length of this vector is the *stretch s*_*v,k*_(*z*) = ∥*∂F*_*v*_(*z*)*/∂z*_*k*_ ∥_2_. The *d* directions span a small box. Its volume is at most the product of the stretches, with equality only if the directions are orthogonal (Hadamard’s inequality). Non-orthogonality is therefore measured by comparing the two:

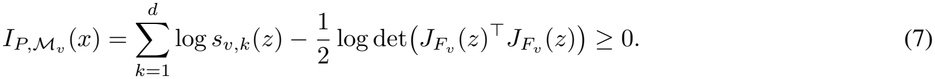

The matrix 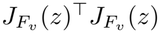 contains the inner products between all pairs of directions (their Gram matrix), and the square root of its determinant is the volume of the box. The index is zero when the directions are exactly orthogonal in image space. For training, we use a closely related penalty that does not require inverting the flow:

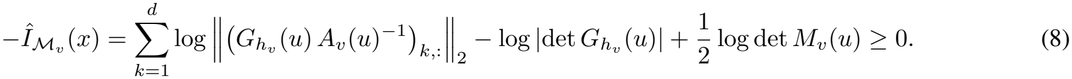

The two values can differ, but they are zero under the same condition (Claim 16 of [13]). They need only *d* × *d* matrices, so they are computed exactly even though the images have millions of voxels. The penalty acts on the angles between the directions but not on their lengths, unlike isometric autoencoder regularizers [76, 77], which constrain both. The lengths can therefore differ, which allows the contours to be ranked by stretch (Figure 2).

**Figure 2:**
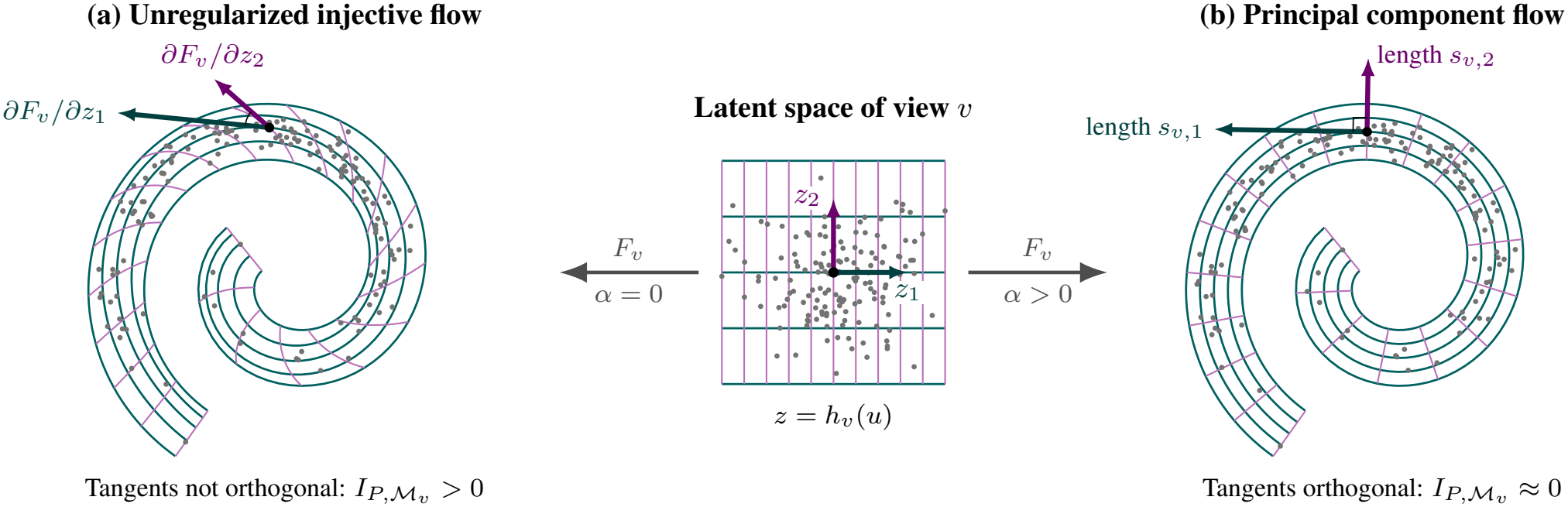
Schematic of the ambient orthogonality penalty [13] for one view, drawn with *d* = 2. The generator *F*_*v*_ maps the latent grid and samples (center) onto the learned manifold, represented by a spiral band. Teal curves vary *z*_1_ with *z*_2_ fixed, and violet curves vary *z*_2_ with *z*_1_ fixed. (a) Without the penalty, a flow can cover the manifold with sheared coordinates, whose tangent vectors *∂F*_*v*_*/∂z*_*k*_ are not orthogonal in image space. (b) With the penalty, the tangents approach orthogonality while their lengths, the ambient stretches *s*_*v,k*_, remain free and rank the contours. The drawing is illustrative: it does not show fitted data, and arrow lengths are not to scale.

#### Linking the views

The flows of all *V* views are trained together with a joint prior on the concatenated vector 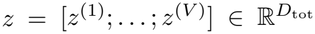, where *D*_tot_ = ∑_*v*_ *d*_*v*_. This prior is a Gaussian copula: each view keeps its own standard Gaussian distribution, and one correlation matrix describes the links between views. The matrix is estimated in three steps:

1. The covariance 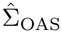 of *z* is estimated on the training data with Oracle Approximating Shrinkage (OAS) [78].
2. Each view is whitened with 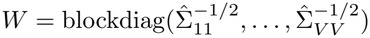, which gives 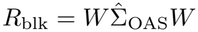. Only the correlations between views remain outside the diagonal blocks.
3. These correlations are reduced by a factor *γ*:

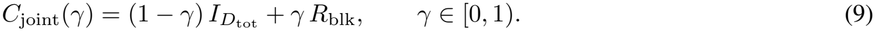

We used *γ* = 0.95 and updated the matrix every 5 epochs. With *γ* = 0, the views are independent, and the model reduces to one iPCF per view. With *γ <* 1, the matrix is always positive definite. Because its diagonal blocks are identity matrices, the scale of each view cannot drift during training, and a missing view can be handled by removing its rows and columns. This prior corresponds to the Gaussian vector copula of Fan and Henry [79].

The joint log-density of all views replaces the separate priors of Eq. (6) with this joint prior:

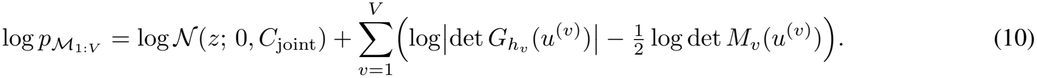

The flows are trained by minimizing the average, over the *N*_tr_ training samples, of the negative log-density plus the penalty of each view:

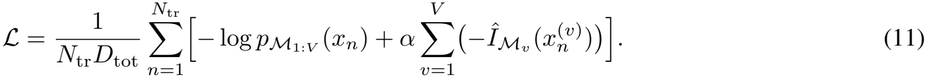

The weight *α* ≥ 0 controls the importance of orthogonality and is increased linearly at the start of training.

#### Ordering the contours

After training, the coordinates of each view are sorted by their mean stretch 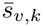 over the cohort. The curves obtained by changing one coordinate at a time are the *principal contours*. Contour #1 changes the image the most, and numerical subscripts on *z* in the Results also denote this rank. The index given in tables and figures (`dim`) is the arbitrary position of the coordinate in the latent vector. It is provided only for reproducibility and is not comparable across views or models. We also measure how well the contours align with the local singular vectors of 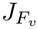, i.e., the directions of largest image change, by the mean cosine similarity between matched directions [13] and by the overlap of the two top-five subspaces.

### 2.2 Clinical Conditioning and Riemannian DCA Operations

#### 2.2.1 Full-Rank Gaussian Conditioning

Because Stages 1 and 2 represent each modality *v* ∈ {1, …, *V*} by a compact vector of nearly orthogonal coordinates 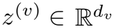 (*d* = 64 in whole-brain DLBS; *d* = 32 in OASIS-3 MTL), the concatenated multiview vector 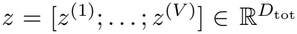 augmented with continuous clinical covariates 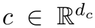 (e.g., age or age and global CDR) is formed as 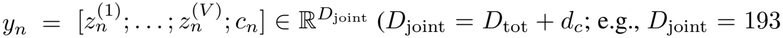 for three-view DLBS with scalar age) and modeled jointly by a full-rank multivariate Gaussian *N* (*µ*, Σ) without low-rank truncation. We estimate *µ* and Σ on the training and validation data using OAS [78],

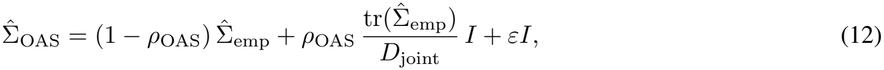

which guarantees positive-definiteness (*ε* = 10^−6^) and reduces estimation error when there are few samples relative to dimensions. For any partition of *y* into observed blocks *O* and unobserved target blocks *U*, we factorize 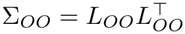 via Cholesky decomposition (with adaptive diagonal jitter) and obtain the exact conditional posterior *p*(*y*_*U*_ | *y*_*O*_) = N(*µ*_*U*|*O*_, Σ_*U*|*O*_) via triangular solves:

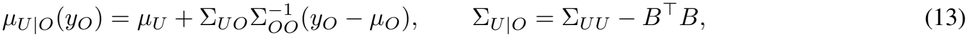

where 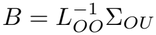.

Concretely, synthesizing a multiview template conditioned on target clinical covariates *c*^∗^ (such as age *a*^∗^ ∈ {25, 85} years in DLBS, or fixed age with CDR ∈ {0, 1} in OASIS-3) proceeds in closed form without retraining: (i) set the observed block to *O* = {*c*} and the target block to *U* = {1, …, *V*}; (ii) evaluate the conditional latent mean 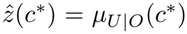 via Eq. (13), which in the scalar-age special case reduces to the coupled multiview regression path

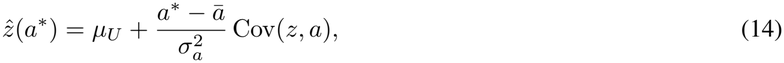

while for multiple covariates (e.g., age and CDR) the Cholesky solve on Σ_*OO*_ automatically accounts for inter-covariate correlations; and (iii) slice 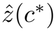 by view and decode each modality synchronously through its nonlinear injective generator, 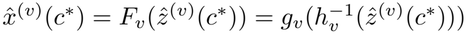. Although 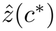 varies linearly with *c*^∗^ in the coupled Gaussian coordinates, decoding through 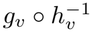 induces nonlinear, cross-modally coherent morphological trajectories on ℳ_1_ × … × ℳ_*V*_. In the experiments reported here, age was centered but not rescaled before OAS shrinkage in DLBS, whereas age and CDR were z-scored in OASIS-3.

#### 2.2.2 Templates, Imputation, Sensitivity Maps, Geodesics, and Distances

The trained multiview iPCF models and joint Gaussian support five quantitative DCA operations:

1. *Population, Fréchet, and conditional multiview templates*. For each view *v*, decoding the latent origin *F*_*v*_(0) and empirical latent mean 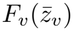 provides central generative references. In addition, we compute an extrinsic *manifold Fréchet mean* constrained to ℳ_*v*_,

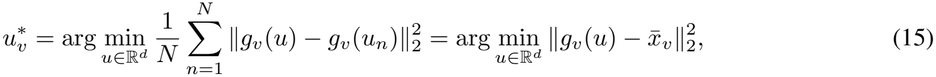

which projects the ambient image average 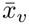 back onto the smooth anatomical manifold ℳ_*v*_. Conditioning Eq. (13) on target clinical covariates (e.g., age or CDR) and decoding *µ*_*v*|*c*_ across all views simultaneously yields coupled, clinically conditioned multiview 3D templates.
2. *Exact 3D cross-modal imputation and voxelwise uncertainty*. Given observed view(s) *O*, decoding *µ*_*U*|*O*_(*z*_*O*_) estimates the missing 3D modality, while drawing *S* samples 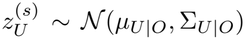 and computing the voxelwise standard deviation of 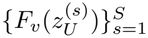 produces 3D spatial uncertainty maps.
3. *3D Jacobian contour sensitivity maps*. For each top-ranked principal contour *k*, forward-mode automatic differentiation yields the exact 3D image-space sensitivity field 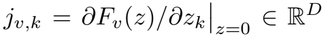, showing where the image changes along contour *k*.
4. *Memory-efficient pullback geodesics*. Between endpoints *u*_0_ and *u*_1_ on ℳ_*v*_, we minimize the discrete ambient curve energy 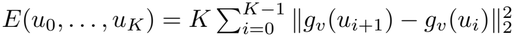 over interior nodes *u*_1_, …, *u*_*K*−1_. These geodesics depend only on the Stage 1A decoder and not on the Stage 2 flow. To make optimization tractable for full-resolution 3D volumes, we exploit the exact analytical gradient

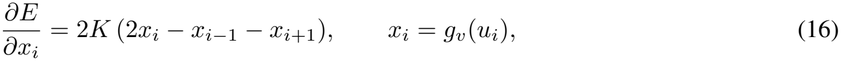

accumulating vector-Jacobian products chunk-by-chunk over interior nodes so only a single decoded 3D volume graph resides in GPU memory at once.
5. *Normative and longitudinal distances*. Each scan is characterized by (a) the joint multiview Mahalanobis distance 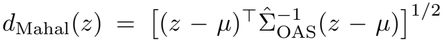; (b) the stretch-weighted norm 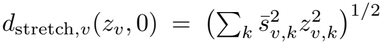 (c) off-manifold residual *r*_⊥,*v*_(*x*) (Eq. (3)); and (d) for longitudinal follow-up visit *j* relative to subject baseline 0, within-subject stretch drift

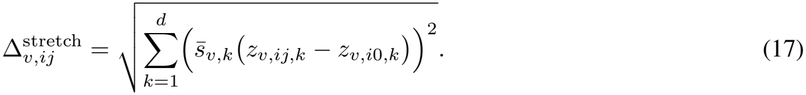

### 2.3 Experimental Design: DLBS Whole-Brain Three-View Lifespan Study

To evaluate scaling to full-brain 1.0 mm-grid multimodal neuroimaging across the adult lifespan, we applied the three-view Riemannian iPCF framework to the Dallas Lifespan Brain Study (DLBS, OpenNeuro `ds004856`) [57]. Complete three-view sessions pairing brain-extracted T1-weighted MRI (`T1`), T1-masked `FLAIR`, and diffusion fractional anisotropy (`FA`) resampled with linear interpolation to the 1.0 mm NKI template [80] (192 × 256 × 224) were tightly cropped without further resampling to 160 × 224 × 192 voxels (6.88 × 10^6^ voxels per volume), yielding 951 complete longitudinal visits across 463 adult participants (Table 1): 463 baseline visits at Wave 1 and 488 follow-up visits at Waves 2 and 3.

**Table 1.** DLBS three-view whole-brain cohort demographics across subject-disjoint Wave 1 training/validation/test splits and out-of-sample longitudinal Waves 2 and 3 follow-ups (Wave 1 baseline height 169.8 *±* 9.8 cm, weight 74.7 *±* 14.9 kg).

| Subset | Subjects | Visits | Female (%) | Age (yr) | Age Range | Edu. (yr) | BMI (kg/m<sup>2</sup>) | MMSE |
|---|---|---|---|---|---|---|---|---|
| Wave 1 Train | 323 | 323 | 62.2 | 58.4 ± 18.0 | 21–89 | 15.8 ± 2.3 | 25.8 ± 4.0 | 28.4 ± 1.3 |
| Wave 1 Val | 71 | 71 | 62.0 | 59.1 ± 19.2 | 21–89 | 15.6 ± 2.1 | 25.5 ± 4.3 | 28.4 ± 1.3 |
| Wave 1 Test | 69 | 69 | 60.9 | 57.5 ± 17.9 | 23–88 | 15.8 ± 2.3 | 26.2 ± 4.0 | 28.5 ± 1.1 |
| Wave 2 (Long.) | 297 | 297 | 64.6 | 61.9 ± 17.2 | 25–93 | 15.9 ± 2.3 | 26.0 ± 4.1 | 29.0 ± 1.3 |
| Wave 3 (Long.) | 191 | 191 | 63.9 | 63.7 ± 16.3 | 31–97 | 16.2 ± 2.1 | 25.8 ± 3.9 | 29.2 ± 1.2 |
| **Total** | **463** | **951** | **63.2** | **60.6 ± 17.6** | **21–97** | **15.9 ± 2.3** | **25.8 ± 4.0** | **28.8 ± 1.3** |

Original acquisition voxel sizes were 1.0 mm isotropic for `T1`, 0.45 × 0.45 × 2.5 mm for most `FLAIR` scans (approximately 6 mm slices in fewer than one in ten), and 1.75 × 1.75 × 3.0 mm for diffusion MRI, so through-plane detail in `FLAIR` and `FA` is interpolated. Acquisition differed across waves. All thick-slice `FLAIR` scans (84 of 463) were acquired at Wave 1, and diffusion MRI changed from a 31-volume sequence at Wave 1 to a different 32-volume sequence in 64 of 297 Wave 2 and all 191 Wave 3 visits. Longitudinal changes in `FLAIR` and `FA` may therefore partly reflect protocol differences. `T1` images were aligned rigidly to the template, and `FLAIR` was aligned rigidly to the corresponding `T1`. `FA` was registered to the template-aligned `T1` of the same session with a rigid plus deformable B-spline SyN transform [81], to reduce geometric distortion in the diffusion images.

Strictly subject-disjoint splits were constructed on Wave 1 baseline scans (323 training, 71 validation, and 69 held-out test subjects), while all Waves 2 and 3 follow-ups were withheld from Stage 1A and Stage 2 training and reserved for longitudinal drift evaluation. These 488 follow-ups are therefore unseen visits but not all unseen participants: 342 belong to training, 77 to validation, and 69 to held-out test participants. Per-scan `T1` and `FLAIR` intensities were robustly scaled by their intra-brain 99th percentile into [0, 1], whereas `FA` was masked and clipped to [0, 1] without rescaling to preserve physical anisotropy units. Stage 1A trained 4-level 3D convolutional autoencoder models (*d* = 64, `base_ch` = 32, `bottleneck_ch` = 24, 11.76M parameters per view, `full_res_refine` enabled, *λ*_L1_ = 0.5, *λ*_∇_ = 0.4, *λ*_*u*_ = 10^−4^, EMA decay 0.999, 200 epochs, effective batch size 16, AdamW with weight decay 10^−4^, 8 warm-up epochs to a learning rate of 10^−3^ followed by cosine decay to 2 × 10^−5^, BF16 distributed across two RTX A6000 GPUs with cosine-annealed small-affine, histogram-warping, and bias-field augmentations zeroed for the final 60 epochs). Stage 1B computed exact 64 × 64 ambient pullback metrics across all 951 visits per view. Stage 2 trained three-view 4-layer, 6-bin neural spline flows jointly under the exact 192 × 192 block-whitened OAS Gaussian copula prior (*γ* = 0.95, *α* = 5, weight decay 3 × 10^−2^), benchmarked directly against decoupled per-view Stage 2 (*γ* = 0). In addition to age and MMSE, unsupervised principal contours and held-out Wave 1 test latents were audited against the full participant demographic table (biological sex, stature, weight, BMI, years of education, and handedness) without any demographic supervision during representation learning.

### 2.4 Experimental Design: OASIS-3 Medial Temporal Lobe Study

To evaluate clinical neurodegeneration modeling and benchmark directly against established regional volumetry, we applied the two-view Riemannian iPCF framework to longitudinal T1-weighted and T2-weighted medial temporal lobe (MTL) MRI from OASIS-3 [58]. Each T1-w and T2-w image was first aligned rigidly to a 1.0 mm whole-brain template, and repeated scans from the same session were averaged. A second rigid registration then aligned the T1-w image to the template and the T2-w image to the T1-w image. For each visit, medial temporal regions were labeled on the whole-head T1-w image with DeepFlash in ANTsXNet [70], and small disconnected label fragments were removed. A single rigid transform was then estimated from the centroids of 14 labeled regions (seven per hemisphere) to the corresponding template centroids. It was applied to both hemispheres and both modalities; image intensities were not used to estimate this transform. For T2-w images it was concatenated with the within-session T2-w to T1-w transform, so each image was interpolated only once. Each hemispheric MTL region was linearly resampled onto a 1.0 mm isotropic grid (40 × 40 × 64 voxels, 102, 400 voxels per hemisphere). Because the transform is rigid, between-subject variation in regional and head size is preserved. Nearly all acquired T1-w voxels were 1.0–1.25 mm per side. Volumes were stored with right hemispheres reflected into left hemispheric orientation (`right2left`) so that both hemispheres share a common anatomical coordinate system.

The T2-w images came from several acquisitions. Most sessions (1, 604 of 2, 383) used 3D turbo spin-echo imaging at 3 T with slices of 1.0–1.2 mm; five of these sessions, not labeled as `acq-TSE` in the dataset, were in fact 2D scans with 4 mm slices. The remaining 779 sessions are labeled `acq-TSE` and are 2D scans with 4.0–5.2 mm slices, so their through-plane detail is interpolated. After the models had been trained, a review of the image headers showed that this label covers three groups: 556 T2-w sessions at 3 T (echo time 86–89 ms); 185 sessions at 1.5 T with a recorded echo time of 15 ms, which corresponds to proton-density rather than T2 weighting; and 38 dual-echo sessions at 1.5 T in which preprocessing had averaged the short- and long-echo images. All sessions were retained in the primary analysis, and results were also computed by acquisition group and after excluding the last two groups (223 sessions, 39 of them in the test set).

Of 4, 780 paired T1-w/T2-w MTL observations, four with empty T2-w scans (two sessions) were excluded by automated screening. All 14 regions were labeled in each of the remaining 2, 388 sessions. A further five sessions (ten observations) were excluded because the T2-w image was visibly misregistered to the T1-w image. This was judged without reference to clinical status, and all five had CDR = 0. The analysis therefore used 4, 766 pairs (2, 383 left, 2, 383 right-to-left) from 1, 238 participants (mean 1.92 visits per subject-hemisphere, maximum 8; 1, 130*/*2, 476 subject-hemispheres longitudinal). Participants were partitioned strictly at the subject level into disjoint training (869 subjects, 3, 314 pairs), validation (187 subjects, 740 pairs), and held-out test (182 subjects, 712 pairs) splits stratified by baseline age, maximum Clinical Dementia Rating (CDR), and longitudinal visit count (Table 2), ensuring that both hemispheres and all serial visits of a given participant remain within a single split. For cohort description, split stratification, and contour associations, each MRI session was assigned CDR, CDR-SB, and MMSE from the nearest clinical assessment within two years. The FreeSurfer benchmark described below uses a stricter 180-day window.

**Table 2.** OASIS-3 medial temporal lobe cohort demographics and strictly subject-disjoint data splits (4, 766 complete 1.0 mm T1-w/T2-w hemispheric pairs across 1, 238 participants. Both hemispheres and all visits of each participant reside strictly within a single split).

| Split | Subjects | Long. Subj. | Sessions | Pairs | Age (yr) | MMSE | CDR = 0 | CDR = 0.5 | CDR ≥ 1 | acq-TSE (%) |
|---|---|---|---|---|---|---|---|---|---|---|
| Train | 869 | 397 | 1,657 | 3,314 | 70.6 ± 9.3 | 28.5 ± 2.5 | 1,314 | 254 | 82 | 32.7 |
| Val | 187 | 86 | 370 | 740 | 70.5 ± 9.4 | 28.4 ± 2.4 | 292 | 53 | 20 | 32.4 |
| Test | 182 | 82 | 356 | 712 | 70.2 ± 9.6 | 28.4 ± 2.3 | 282 | 51 | 22 | 32.9 |
| Total | 1,238 | 565 | 2,383 | 4,766 | 70.5 ± 9.4 | 28.4 ± 2.4 | 1,888 | 358 | 124 | 32.7 |

Each volume was normalized per scan using robust [*p*_01_, *p*_99_] intensity scaling over nonzero voxels into [0, 1]. For each view (`T1_MTL`, `T2_MTL`), Stage 1A trained `SmoothConvAE3D` with *L* = 3 levels, `base_ch` = 32, `bottleneck_ch` = 24, *d* = 32 (3.61M parameters per view), `full_res_refine` enabled, *λ*_L1_ = 0.5, *λ*_*∇*_ = 0.4, *λ*_*u*_ = 10^−4^, EMA decay 0.999, and BF16 mixed precision for 160 epochs (batch size 32, AdamW, cosine LR 10^−3^ → 2 × 10^−5^). Intensity-only ANTsPy augmentations (histogram warping *σ*_hist_ : 0.04 → 0 and simulated bias field *σ*_bias_ : 0.15 → 0, with zero geometric or additive noise perturbation) were annealed over the first 70% of epochs and disabled for the final 48 epochs. Stage 1B computed exact pullback metrics *M*_*v*_(*u*) across all 4, 766 pairs. Stage 2 trained 6-layer, 8-bin neural spline flows on the training split for up to 150 epochs with 25 warm-up epochs, either jointly under the OAS Gaussian copula prior (*γ* = 0.95) or decoupled (*γ* = 0), each at *α* ∈ {0, 1, 5}. The primary model uses the copula prior with *α* = 5. The retained checkpoint minimized the validation objective, i.e., the negative manifold log-likelihood plus the *α*-weighted orthogonality penalty.

### 2.5 Comparison Methods and Statistical Analysis

To identify what each component contributes, we compared four models with the same latent dimension per view (*d* = 64 in DLBS, *d* = 32 in OASIS-3) and the same subject splits:

1. *Voxel PCA*: linear PCA of the image voxels, with no neural network;
2. *No flow* (latent PCA): PCA of the Stage 1A latent vectors *u*, which retains the autoencoder and pullback metric but omits Stage 2;
3. *Decoupled iPCF*: Stage 2 flows trained separately for each view (*γ* = 0 in Eq. (9));
4. *Copula iPCF*: Stage 2 flows trained jointly by minimizing Eq. (11) with the copula prior of Eq. (9) (*γ* = 0.95).

For each model, an OAS joint Gaussian across views was fitted on the training and validation data and used for conditional imputation. PCA bases, scaling, and classifiers were also fitted without test data. Like the autoencoder, voxel PCA was fitted to the training images only. Voxel PCA and the no-flow model use unscaled principal component scores unless stated otherwise. Because distances in latent space depend on how each model scales its coordinates, cross-modal retrieval ranked candidates by the conditional Gaussian log-density of the target latent vector given the source. Log-likelihoods are compared only among models that share the same Stage 1A manifold, because densities on different manifolds are not commensurable. Image similarity was computed inside a common mask for all methods. To assess the plausibility of decoded images in DLBS, we varied each of the six leading coordinates of voxel PCA (ordered by variance), the no-flow model, and the copula iPCF (both ordered by mean stretch) from −2.5 to +2.5 standard deviations around the training and validation mean, in steps of 0.5. We measured the fraction of voxels outside the template brain mask with absolute intensity above 0.05, averaged it over coordinates and steps, and compared it with the 69 held-out Wave 1 scans. The fraction of intensities outside [0, 1] was not used to compare models, because the Sigmoid output of the decoder makes it zero by construction.

In OASIS-3, contours were selected for their association with age or CDR on the training and validation data, and the association was then measured on test participants. Unless noted otherwise, confidence intervals and paired comparisons used 10, 000 bootstrap resamples of participants, keeping all observations of a participant together. *P* values are not corrected for multiple comparisons unless stated. To assess variability across random initializations in OASIS-3, Stages 1A, 1B, and 2 were trained three times with different seeds. Tables report the first training unless noted, and the text gives the range over the three. For paired comparisons across trainings, the difference for each image pair was averaged over the three seeds before resampling participants, so these intervals reflect variability between participants but not between trainings.

#### 2.5.1 Attribution of Longitudinal Change to Latent Axes

This additional analysis tests whether the image change between two visits can be divided among the latent axes. It has three steps.

##### A common path between the two visits

Let *u*_0_ and *u*_1_ be the Stage 1A latent vectors of two visits of one participant. All models follow the same path *u*(*t*) = *u*_0_ + *t* (*u*_1_ − *u*_0_), *t* ∈ [0, 1], and therefore the same sequence of decoded images *x*(*t*). The total change is identical for all models, and only its division among the axes differs. We follow a path, rather than compare only its two ends, because the image change produced by one axis depends on the current anatomy.

##### One contribution per axis

At each point of the path, the rate of image change 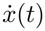 is a sum of one contribution per axis. In the coordinates *z* of a given model with generator *F*,

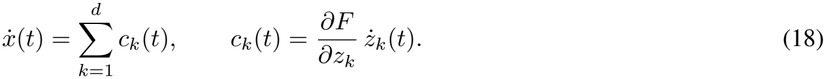

Each *c*_*k*_ is itself an image. It shows how the anatomy changes along axis *k*, given how fast the participant moves along that axis.

##### Do the contributions add up?

We measure the size of a change by its squared norm. The size of the total change is the sum of the sizes of the contributions plus the inner products between them:

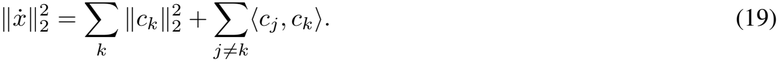

The last term belongs to pairs of axes and cannot be assigned to either one. It vanishes when the axes are orthogonal in image space, as they are for linear PCA. The change can then be divided exactly, and one can state, for example, that a given contour accounts for 30% of it. We therefore measured the size of this term in two ways, relative to the total change 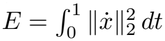:

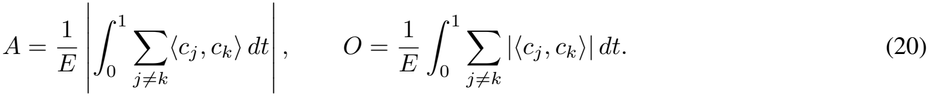

The *additivity error A* is the difference between the sum of the parts and the total. A value of 0.10 means that the parts add up to 90% or 110% of the total change. The *overlap O* adds the absolute values of the inner products, so positive and negative terms cannot cancel. It is always at least as large as *A*. A small *A* with a large *O* means that the sum is correct but that the individual parts are not reliable. The integrals were computed from the exact pullback metrics with five-point Gauss–Legendre quadrature. Nine points gave the same conclusions.

##### Primary tests

The primary analysis used all consecutive visits of the same participant and hemisphere with the same T2-w acquisition type (196 test pairs, 68 participants) and compared the copula iPCF with the no-flow model, averaged over the three trainings. Success of each of four tests (*A* and *O* on each view, Holm-corrected) required a mean reduction of at least 20%, a 95% confidence interval below zero, and the same sign in every training. No pair was excluded. These criteria were recorded in the project repository before the test data were evaluated. The measures themselves were developed on the validation split. An initial version moved each axis by its full change in a single step and included pairs with different acquisitions; it was replaced because it produced implausible images for large changes, and it is reported as a secondary analysis. The lower local non-orthogonality of iPCF on the test images was already known, so a benefit was partly expected.

#### 2.5.2 Benchmarking Against FreeSurfer Regional Volumetry

Hemispheric iPCF measurements were averaged bilaterally per MRI session and merged with OASIS-3 FreeSurfer outputs [59] and the nearest Uniform Data Set (UDS) clinical assessment within 180 days, yielding 1, 966 matched sessions across 1, 113 participants (853 follow-ups of an earlier matched session, across 469 participants; 292 held-out test sessions across 164 participants). As a volumetric comparator, we defined a FreeSurfer Alzheimer’s disease signature volume (`FS_AD_Signature`) as the bilateral mean sum of hippocampal, entorhinal, and parahippocampal volumes (thickness-based composites have been recommended elsewhere [60]), alongside total hippocampal volume (`FS_Hippocampus`) and estimated total intracranial volume (ICV). As a secondary comparator we computed the unweighted mean cortical thickness of six bilateral regions (entorhinal, inferior temporal, middle temporal, inferior parietal, fusiform, and parahippocampal). This set overlaps with, but is not identical to, the composite recommended in [60].

Associations with MMSE and CDR Sum of Boxes (CDR-SB) beyond FreeSurfer volumes were tested with linear mixed-effects models. The reference model contained baseline FreeSurfer AD signature volume, its change, elapsed time, age, ICV, and a random intercept for each participant. Clinical discrimination (CDR *>* 0 vs. CDR = 0) was evaluated on the held-out test split (*n* = 292 sessions, 58 with CDR *>* 0) using ridge-penalized logistic regression. The penalty was chosen by 5-fold cross-validation grouped by participant within the training and validation data, and predicted probabilities were averaged over 20 random fold assignments.

### 2.6 Implementation

All methods are implemented in two open-source Python packages of the ANTsX ecosystem [61]. `ANTsNormalizingFlows` provides the pullback metrics, Stage 2 training for one or more views, including incomplete views, and the DCA operations. `ANTsTorch` provides the autoencoder architectures and the training and evaluation workflows.

## 3 Results

### 3.1 Dividing Real Anatomical Change Among Latent Axes

We first asked whether the flow makes the latent axes more useful than those of the same autoencoder without a flow. When a participant returns for a second scan, the image has changed. If the axes are orthogonal in image space, this change can be divided into one part per axis without counting any part twice. This matters when a change must be interpreted axis by axis, for example to report how much of it lies along a contour associated with age. Two properties are needed. The parts must add up to the total change, which we measure with the *additivity error*. Each part must also belong to one axis rather than being shared with others, which we measure with the *overlap*. Both measures are needed because positive and negative overlaps can cancel. The sum of the parts can then be correct even though the individual parts are misleading. Both are zero when the axes are orthogonal.

We tested this on 196 pairs of consecutive visits from 68 held-out OASIS-3 participants (Section 2.5.1). All models used the same decoder and the same images, so only the axes differed. The copula iPCF met the prespecified criteria in all four primary tests (Figure 3, Table 3). Compared with the no-flow model, it reduced the additivity error by 20.5% on T1-w and 36.9% on T2-w images. It reduced the overlap between axes by 24.0% and 34.4%. The sign was the same in all three trainings. The T1-w additivity error only just exceeded the prespecified 20% reduction. With the flow, the sum of the parts therefore differed from the total change by about 7% on average, compared with 9% to 11% without it. The remaining overlap (0.75 to 0.76, relative to the total change) shows that the contribution of a single axis is still approximate. The differences from the original autoencoder axes were larger, between 44% and 57%. The benefit came from the flow and its orthogonality penalty rather than from joint training. Decoupled iPCF gave similar results, whereas a flow trained without the penalty was far worse than no flow at all (additivity error of 515% and 455% in the one training available).

**Figure 3:**
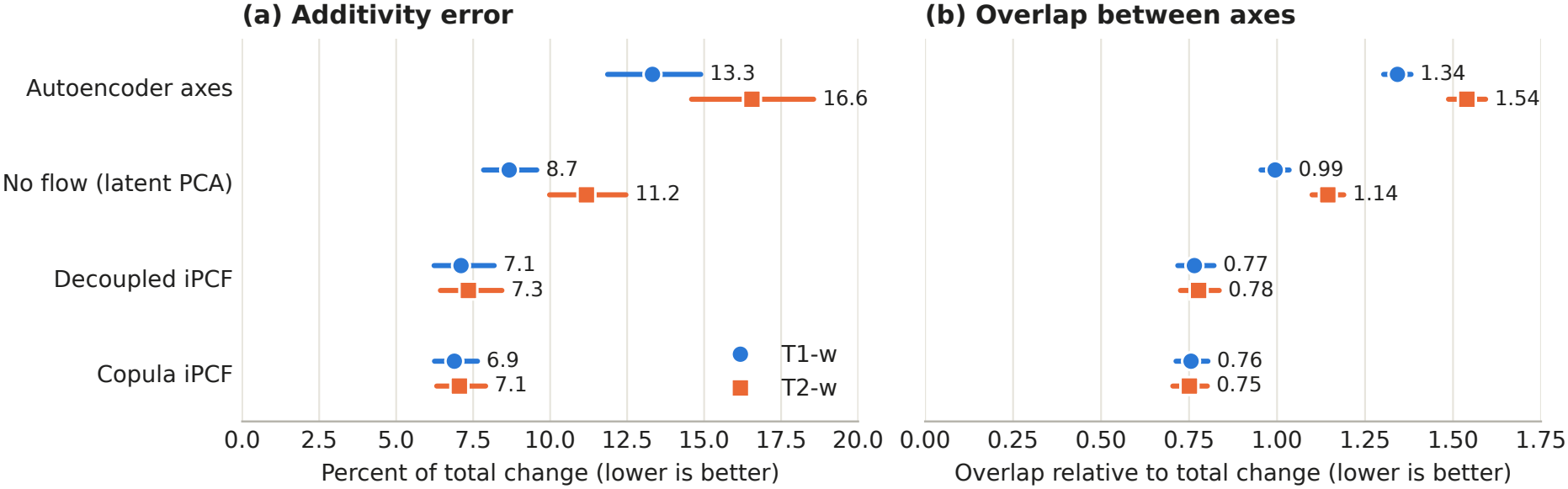
Attribution of image change between consecutive visits to individual latent axes in held-out OASIS-3 participants (196 pairs, 68 participants, same T2-w acquisition at both visits). (a) Additivity error: absolute difference between the sum of the parts and the total change. (b) Overlap: sum of the absolute inner products between the contributions of different axes. Both are zero for perfectly orthogonal axes. Markers are means over three trainings, with participant-level bootstrap 95% confidence intervals. All models share the same decoder.

**Table 3:** Primary tests of change attribution in held-out OASIS-3 participants (196 pairs, 68 participants): copula iPCF compared with the same autoencoder without a flow. Values are means over three trainings; both measures are relative to the total change. Confidence intervals use a participant-level bootstrap, and *p* values are Holm-corrected for the four tests.

| View | Measure | Copula iPCF | No flow | Difference [95% CI] | Reduction | *p* |
|---|---|---|---|---|---|---|
| T1_MTL | Additivity error | 0.069 | 0.087 | −0.018 [−0.028, −0.007] | 20.5% | 0.001 |
|  | Overlap | 0.756 | 0.995 | −0.239 [−0.269, −0.204] | 24.0% | < 0.001 |
| T2_MTL | Additivity error | 0.071 | 0.112 | −0.041 [−0.052, −0.030] | 36.9% | < 0.001 |
|  | Overlap | 0.751 | 1.144 | −0.393 [−0.429, −0.352] | 34.4% | < 0.001 |

Secondary analyses showed where this advantage holds. It was also present between different participants matched for sex, hemisphere, and T2-w acquisition, with reductions of 25% to 42%. It was not present for the copula model on T2-w images when visits with different T2-w acquisitions were included. The mean additivity error was then higher than without the flow (26.3% vs. 10.7%, 348 pairs), because of extreme values in some pairs whose acquisition had changed. In one training, 31 pairs had an error above 100%, compared with two and none in the others. Decoupled iPCF had no such T2-w failures. The advantage also requires following the change along a path. When each axis was instead moved by its full change in a single step, the reduction was 26% on T2-w images and not significant on T1-w images (10%), and there was no advantage for the larger differences between participants.

### 3.2 Whole-Brain Lifespan Three-View Modeling in DLBS

We next applied the framework to whole-brain images of the Dallas Lifespan Brain Study (Table 1). The comparison models (voxel PCA, no flow, and decoupled flows) are defined in Section 2.5.

#### 3.2.1 Lifespan Templates, Unsupervised Demographic Contours, and Cross-Sectional Phenotyping

Population templates decoded from the three-view copula model resembled the ANTsX cohort templates in all three modalities (Figure 4; `T1`: *r* = 0.879, PSNR = 19.28 dB; `FLAIR`: *r* = 0.808, 18.44 dB; `FA`: *r* = 0.860, 17.81 dB). They reproduced the overall anatomy but were smoother, particularly in the cortex. Manifold Fréchet means were less similar (*r* = 0.841, 0.751, and 0.772, respectively). Conditioning the joint Gaussian prior on age via Eqs. (13)–(14) yielded lifespan templates that change consistently across the three views (Figure 4): between age 25 and age 85, the decoded templates jointly exhibit progressive ventricular enlargement, diffuse cortical sulcal widening, periventricular `FLAIR` contrast changes, and anterior white-matter `FA` attenuation across aligned tri-planar slices.

**Figure 4:**
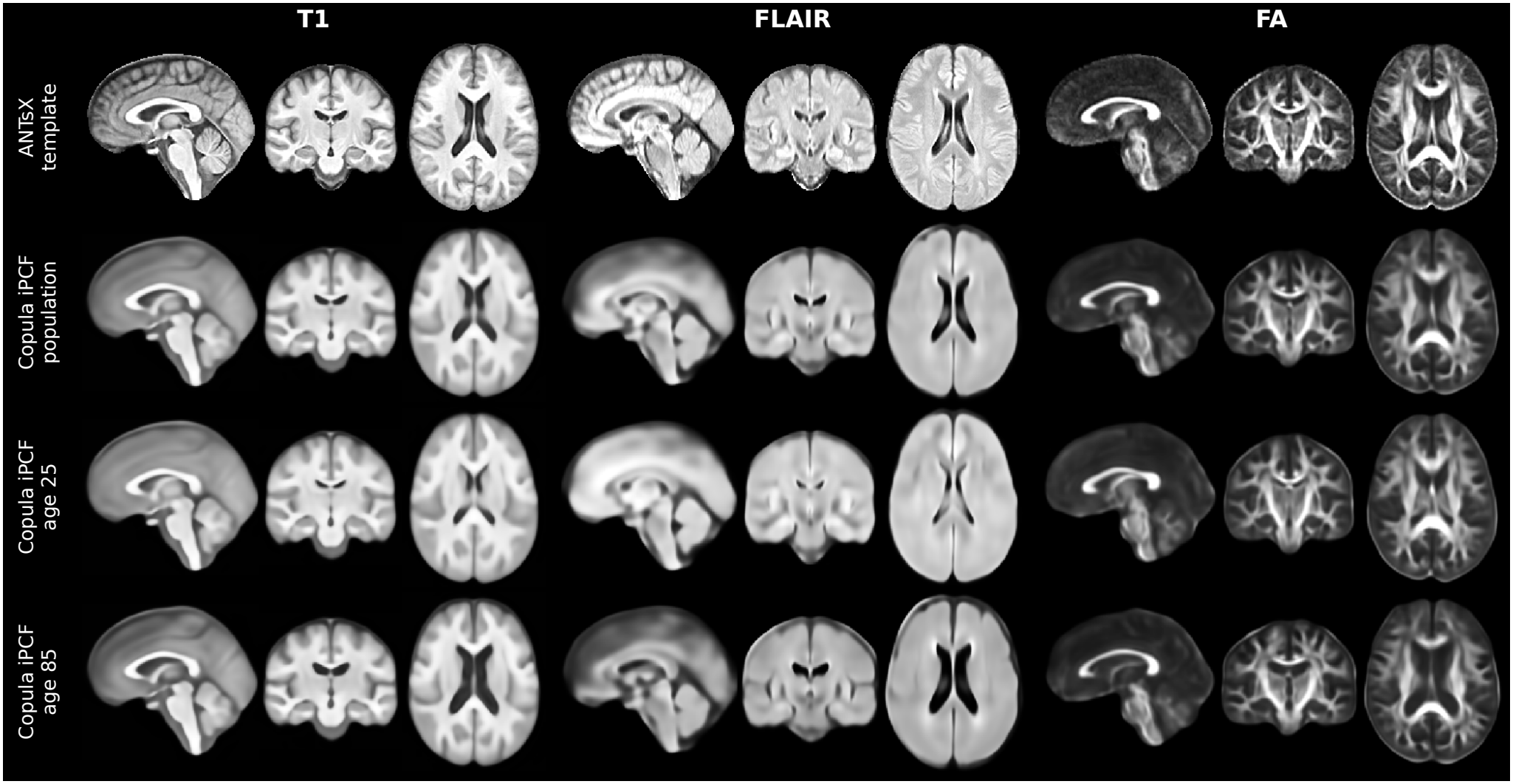
Whole-brain templates of the DLBS cohort on a 1.0 mm grid, shown at the same sagittal, coronal, and axial slices. First row: ANTsX templates built from the cohort images by registration. Second row: population template decoded from the mean latent vector of the copula iPCF (*d* = 64, *α* = 5, *γ* = 0.95). Third and fourth rows: templates conditioned on age 25 and age 85 (Eq. (14)). The ventricles are larger and the sulci wider at age 85. Each modality uses one gray scale for all rows. The ANTsX templates have arbitrary units and were rescaled by their 99th percentile.

We compared the contours with participant demographics, which were not used in training. A similar pattern appeared in all three modalities (Table 4 and Figures 5–6). Because DLBS volumes are rigidly aligned to the 1.0 mm NKI template (preserving physical head size), the leading contour in every modality (**contour #1**: stretch 58.3 on `T1`, 86.7 on `FLAIR`, and 45.5 on `FA`) tracked *biological sex and overall head and body size* (Figure 5), with a single-contour sex AUC of 0.891, 0.896, and 0.799, respectively, and only a weak association with age (|*ρ*_age_| = 0.11–0.24). On `T1`, contour #2 captured a second axis of body size (*ρ*_height_ = +0.536). All three views were masked with the same T1-derived brain mask, so they share the outer brain contour. We tested this dependence without the network by restricting every view to one fixed interior region, identical for all subjects. Principal component analysis followed by canonical correlation analysis still matched 92.8–100.0% of held-out test participants between `T1` and the other views, so cross-modal matching does not require the outer contour. In contrast, the held-out sex AUC of the first linear principal component fell from 0.909 to 0.720 on `T1`, from 0.877 to 0.642 on `FLAIR`, and from 0.896 to 0.795 on `FA`. The prominence of sex and cranial scale along the leading contour, and its agreement across views, may therefore largely reflect the shared brain outline.

**Figure 5:**
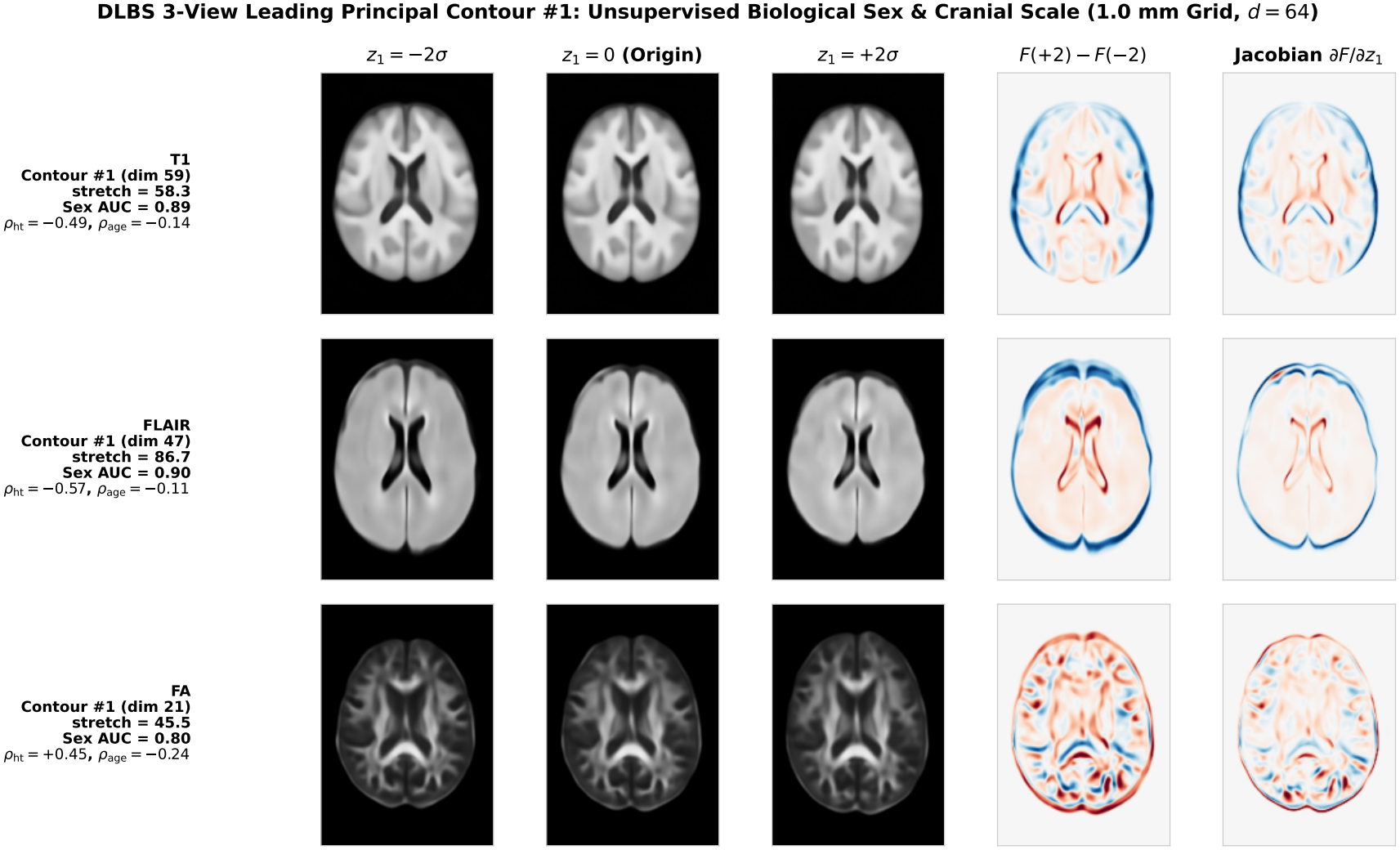
Leading principal contour #1 across all three DLBS modalities (1.0 mm grid, *d* = 64, three-view copula iPCF, *α* = 5, *γ* = 0.95; superior ventricular axial slice, anterior at top). With zero demographic supervision, the highest-stretch contour in every view tracks global cranial scale and biological sex (`T1` sex AUC = 0.89, *ρ*_height_ = −0.49; `FLAIR` AUC = 0.90, *ρ*_height_ = −0.57; `FA` AUC = 0.80, *ρ*_height_ = +0.45), with Jacobian maps *∂F/∂z*_1_ concentrated along the outer cortical/cranial envelope and, on `T1` and `FLAIR`, the ventricular margins, and only weakly correlated with chronological age (|*ρ*_age_| = 0.11–0.24).

**Figure 6:**
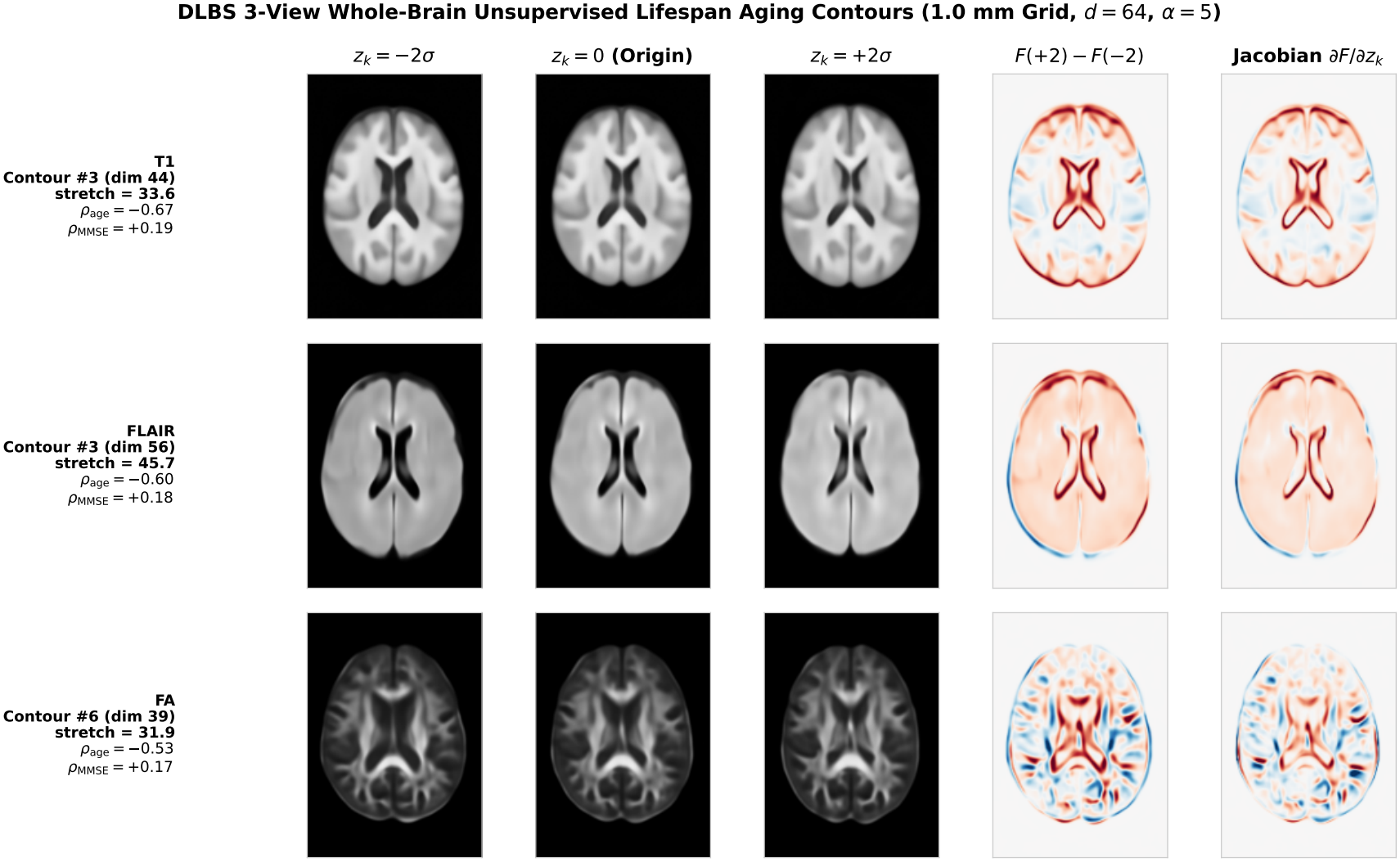
Strongest unsupervised whole-brain lifespan aging contour in each DLBS modality (1.0 mm grid, *d* = 64, three-view copula iPCF, *α* = 5, *γ* = 0.95; superior ventricular axial slice, anterior at top). Across all 951 visits (ages 21–97) with zero age supervision, `T1` contour #3 (*ρ*_age_ = −0.67), `FLAIR` contour #3 (*ρ*_age_ = −0.60), and `FA` contour #6 (*ρ*_age_ = −0.53) show cortical thinning, ventricular/Sylvian widening, and white-matter tract anisotropy loss, separately from the cranial-scale contour in Figure 5.

**Table 4.** Unsupervised demographic audit of leading stretch-ordered principal contours (DLBS three-view copula iPCF, *d* = 64, *α* = 5, *γ* = 0.95) across all 951 visits. Demographic data were not used in training.

| View | Rank (Dim) | Stretch | *ρ*<sub>age</sub> | Sex AUC | *ρ*<sub>sex</sub> | *ρ*<sub>height</sub> | *ρ*<sub>weight</sub> | *ρ*<sub>BMI</sub> | *ρ*<sub>MMSE</sub> |
|---|---|---|---|---|---|---|---|---|---|
| T1 | **#1 (**dim 59**)** | **58.3** | −0.139 | **0.891** | **−0.653** | −0.487 | −0.381 | −0.114 | +0.104 |
|  | **#2 (**dim 20**)** | **46.1** | +0.085 | 0.838 | +0.564 | **+0.536** | +0.313 | +0.008 | −0.051 |
|  | **#3 (**dim 44**)** | **33.6** | **−0.666** | 0.621 | +0.202 | +0.268 | +0.108 | −0.054 | **+0.186** |
| FLAIR | **#1 (**dim 47**)** | **86.7** | −0.106 | **0.896** | **−0.661** | **−0.567** | −0.372 | −0.056 | +0.083 |
|  | #2 (dim 59) | 67.9 | +0.231 | 0.779 | −0.466 | −0.355 | −0.253 | −0.051 | −0.012 |
|  | **#3 (**dim 56**)** | **45.7** | **−0.604** | 0.588 | −0.147 | −0.077 | −0.131 | −0.116 | **+0.176** |
| FA | **#1 (**dim 21**)** | **45.5** | −0.244 | **0.799** | **+0.500** | **+0.452** | +0.250 | −0.013 | +0.059 |
|  | #4 (dim 34) | 32.3 | +0.408 | 0.541 | −0.068 | −0.080 | +0.061 | +0.146 | −0.126 |
|  | **#6 (**dim 39**)** | **31.9** | **−0.534** | 0.560 | −0.100 | −0.008 | −0.025 | −0.025 | **+0.168** |

Separately from sex and cranial scale, **contour #3** on `T1` (*ρ*_age_ = −0.666) and `FLAIR` (−0.604) and **contour #6** on `FA` (−0.534) captured whole-brain adult aging (cortical thinning, ventricular/Sylvian widening, and white-matter tract anisotropy loss; Figure 6). Restricting the analysis to the 463 baseline scans gave similar associations (e.g., `T1` contour #1 with sex, *ρ* = −0.632; `T1` contour #3 with age, *ρ* = −0.686), so they were not inflated by repeated visits. Associations of other contours with BMI, education, and handedness were weak (|*ρ*| ≤ 0.21). The flow is not required for this separation. In the same Wave 1 participants, the first principal component of voxel PCA and of the autoencoder latent vectors also captured sex (AUC = 0.88–0.91 in all views, versus 0.80–0.89 for contour #1 of the copula flow), and the second captured age. Age correlations of the strongest component were 0.62, 0.69, and 0.73 for voxel PCA on `T1`, `FLAIR`, and `FA`; 0.73, 0.67, and 0.65 for the autoencoder latent vectors; and 0.69, 0.55, and 0.55 for the copula flow. The iPCF contours therefore offer a nonlinear description of these axes rather than a stronger association with them.

On strictly held-out Wave 1 test participants (*n* = 69), linear probes fitted solely on Wave 1 Train+Val three-view copula latents (192D) accurately predicted multiple demographic phenotypes simultaneously: biological sex reached AUC = 0.981 (94.2% accuracy, exceeding every single modality: `T1` 0.927, `FLAIR` 0.952, `FA` 0.959); brain age achieved *R*^2^ = 0.872 and MAE = 5.17 years (Spearman *ρ* = +0.942, vs. *R*^2^ = 0.851, MAE = 5.47 years decoupled); and stature, weight, and BMI reached *ρ* = +0.681 (MAE = 5.8 cm), *ρ* = +0.618 (MAE = 9.1 kg), and *ρ* = +0.534 (MAE = 2.6 kg*/*m^2^), respectively. When modalities were missing and the brain-age model was not retrained, imputing withheld `T1` latents from `FLAIR`+`FA` yielded MAE = 4.61 years (versus 5.11 years decoupled), and predicting from `T1` alone while imputing `FLAIR+FA` gave 7.75 years (versus 8.65 years decoupled). In paired subject bootstraps on these 69 participants, the copula advantage was supported only in this last setting (difference 0.90 years, 95% CI [0.05, 1.70]). It was not established with all views observed (0.30, [−0.48, 1.09]) or with `T1` imputed (0.50, [−0.16, 1.17]), and the lower error with imputed than with observed `T1` was also inconclusive (0.57, [−0.02, 1.15]). The copula flow did not differ significantly from the no-flow model in any brain-age setting (all *p* ≥ 0.17). With `T1` imputed, its error was lower than that of voxel PCA (difference 1.28 years, 95% CI [0.42, 2.17]).

#### 3.2.2 Out-of-Sample Longitudinal Aging and Stability Across Waves 2 and 3

Because all 488 follow-up visits in Wave 2 (*n* = 297, mean interval Δ*t* = 3.94 years) and Wave 3 (*n* = 191, mean Δ*t* = 8.71 years) were withheld from Stage 1A, Stage 2, and probe training, they provide a longitudinal evaluation of both geometric stability and aging sensitivity across nearly a decade (Figure 7). Because 419 of these visits come from participants whose Wave 1 scan was used for training or validation, this evaluation is out-of-sample at the visit level. Only the 69 follow-ups of held-out test participants are also out-of-sample at the participant level.

**Figure 7:**
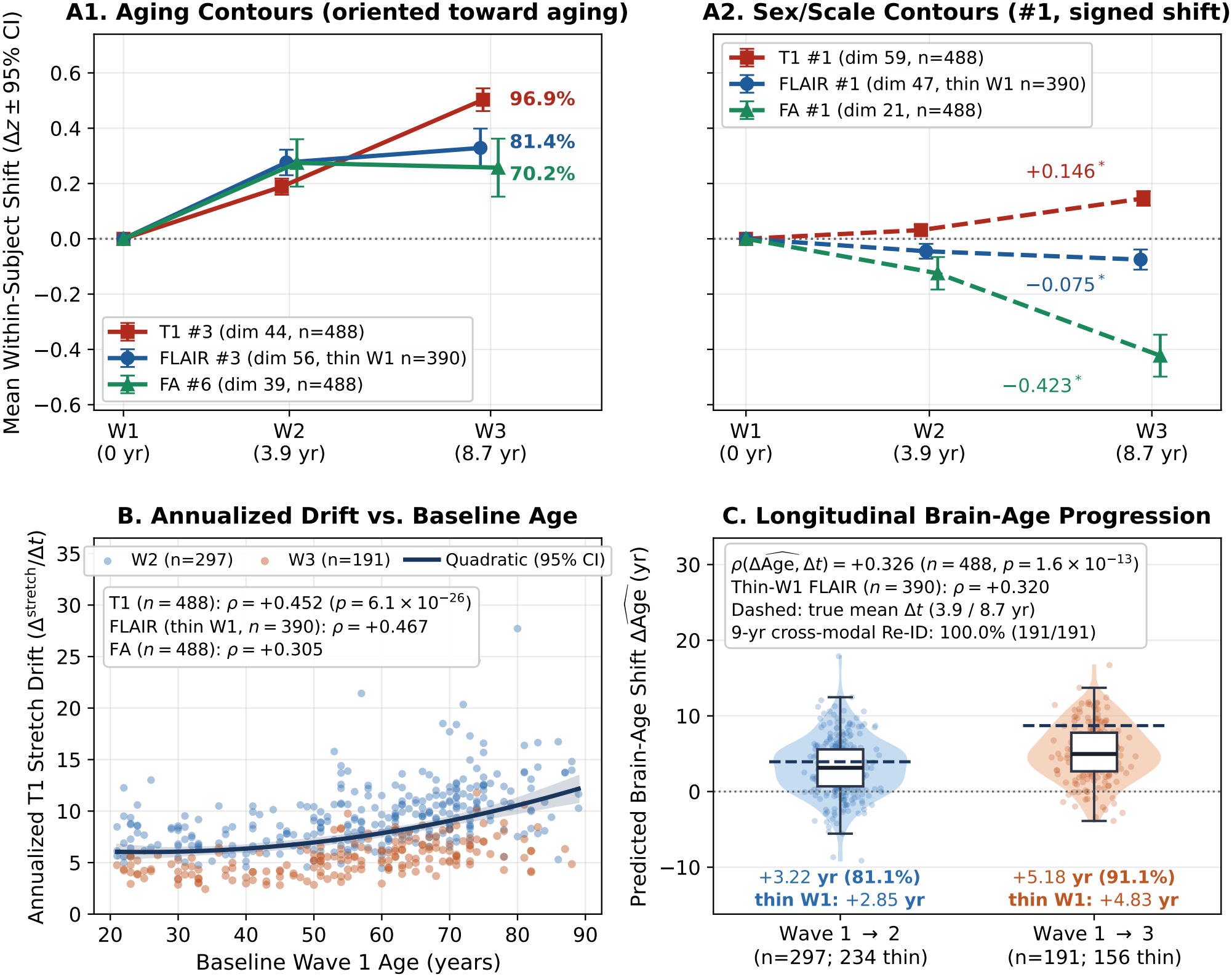
Longitudinal evaluation across 488 DLBS follow-up visits withheld from training: Waves 2 (*n* = 297, mean 3.9 yr) and 3 (*n* = 191, mean 8.7 yr). (A1) Mean within-subject shifts from the Wave 1 baseline along the aging contours, oriented toward aging; percentages give the proportion of participants who shifted in the aging direction at Wave 3. (A2) Signed shifts along the sex/cranial-scale contours, which also moved significantly in every view. `FLAIR` results use the 390 follow-ups with a thin-slice baseline; error bars are 95% confidence intervals. (B) Annualized `T1` stretch-drift rate (Δ^stretch^*/*Δ*t*) is higher at older baseline ages (`T1` *ρ* = +0.452, *p* = 6.1 *×* 10^−26^). (C) Longitudinal predicted brain-age progression from the frozen Wave 1 model (81.1% increasing at Wave 2, 91.1% at Wave 3; dashed bars indicate true mean elapsed Δ*t*), alongside 100.0% 9-year cross-modal re-identification (`FLAIR`+`FA` Wave 3 → `T1` Wave 1 among all 463 participants).

First, participants shifted in the aging direction along the unsupervised aging contours (Figure 7A). Along `T1` contour #3, 77.8% of participants did so at Wave 2 and 96.9% (185*/*191) at Wave 3 (mean Δ*z*_3_ = −0.189 and −0.503). The shifts were also consistent along `FLAIR` contour #3 (79.5% and 81.4%) and `FA` contour #6 (69.4% and 70.2%; all *p <* 10^−6^). Longitudinal `FLAIR` results are restricted to the 390 follow-ups with a thin-slice baseline. The sex/cranial-scale contours were highly reproducible (test–retest *r* = 0.94–0.99) but also shifted in every view, so the separation of stable anatomy from aging is only partial. Part of the `FA` shift may reflect a change of diffusion sequence.

Restricting these analyses to the 69 follow-up visits of held-out test participants (42 at Wave 2, 27 at Wave 3) gave similar results for `T1` contour #3, which shifted in the aging direction in 83.3% of participants at Wave 2 (*p* = 2.9 × 10^−6^) and in all 27 at Wave 3 (*p* = 1.5 × 10^−8^). In the same visits, stretch drift increased with elapsed time in `T1` (*ρ* = +0.313, *p* = 0.009) but not detectably in `FLAIR` (*n* = 59 with a thin-slice baseline, *ρ* = +0.133, *p* = 0.32) or `FA` (*ρ* = +0.078, *p* = 0.52), and all 69 visits were matched to the correct Wave 1 participant among 463 using `T1`, `FLAIR`, three-view, or cross-modal `FLAIR+FA → T1` latents (66*/*69 with `FA` alone).

Compared with the simpler models on these held-out follow-ups, the shift along the `T1` aging contour was more strongly correlated with elapsed time for the copula flow (*ρ* = 0.399) than for the no-flow model (0.207; difference 0.192, 95% CI [0.071, 0.310]) or voxel PCA (0.228; difference 0.171, [0.025, 0.316]). The size of the Wave 3 shift did not differ from the no-flow model (0.354 vs. 0.324 baseline standard deviations, *p* = 0.25). This correlation arises between waves. Within Wave 2 or Wave 3 alone, no method showed a correlation with elapsed time, either in the held-out participants or in all follow-ups (for the copula flow, *ρ* = −0.01 within Wave 2 and 0.07 within Wave 3). The contour therefore distinguishes shorter from longer follow-up but does not resolve differences of a year or two.

Second, within-subject stretch drift 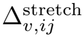 increased with elapsed follow-up time (`T1`: Wave 2 mean 37.4 vs. Wave 3 46.6, *ρ* = +0.264, *p* = 3.3 × 10^−9^ using exact MRI intervals; `FLAIR`, thin-slice baseline: 56.3 → 70.7, *ρ* = +0.239, *p* = 1.7 × 10^−6^), and the *annualized* drift rate 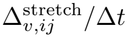 was higher in participants with older baseline Wave 1 age across all three modalities (`T1`: *ρ* = +0.452, *p* = 6.1 × 10^−26^; `FLAIR`, thin-slice baseline: *ρ* = +0.467, *p* = 1.5 × 10^−22^; `FA`: *ρ* = +0.305, *p* = 5.7 × 10^−12^; Figure 7B), consistent with faster structural and white-matter change in later life. Because stretch drift is an unsigned norm, it includes a positive contribution from scan–rescan variability: mean `T1` drift rose only 1.25-fold while the mean interval rose 2.2-fold, so annualized rates depend on interval length and should not be read as a direct measure of within-subject acceleration. In addition, `T1` drift was not positively correlated with elapsed time within Wave 2 (*ρ* = −0.15, *n* = 297) or within Wave 3 (*ρ* = −0.06, *n* = 191), so the pooled correlation mainly reflects the difference between the two follow-up waves.

Third, applying the frozen Wave 1 Train+Val brain-age predictor directly to unseen Waves 2 and 3 scans tracked longitudinal aging (Figure 7C): predicted brain age increased by +3.22±3.70 years at Wave 2 (81.1% increasing, *p* = 2.9×10^−32^) and +5.18 ± 3.67 years at Wave 3 (91.1% increasing, *p* = 1.9 × 10^−30^; 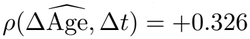, *p* = 1.6 × 10^−13^ overall, and *ρ* = +0.375, *p* = 1.5 × 10^−3^ on the 69 follow-up visits of strictly held-out test subjects). The mean predicted increase at Wave 3 was thus smaller than the elapsed interval (5.18 vs. 8.71 years), indicating attenuation of predicted longitudinal change. Excluding visits with a thick-slice `FLAIR` baseline gave similar increases (+2.85 and +4.83 years, *n* = 390). Finally, despite nearly a decade of aging, individual anatomy remained recognizable: matching unseen Wave 2 and Wave 3 scans against the full gallery of all 463 Wave 1 participants achieved 100.0% top-1 longitudinal re-identification in `T1` (64D), `FLAIR` (64D), and three-view (192D) latents at both 4 and 9 years (95.6% and 93.7% in `FA` alone), and achieved 100.0% top-1 *cross-modal* longitudinal re-identification when matching unseen Wave 2 (297*/*297) and Wave 3 (191*/*191) `FLAIR+FA` scans back to Wave 1 `T1` via closed-form Cholesky imputation.

#### 3.2.3 Pullback Geometry, Three-View Copula Coupling, and Imputation

Across all 951 whole-brain visits, Stage 1B exact 64 × 64 pullback metrics were well conditioned in all three modalities (`T1`: median *κ*(*M*) = 32.7, 95th percentile 43.2, intra-brain RMSE = 0.145; `FLAIR`: median *κ*(*M*) = 48.7, 95th percentile 64.0, RMSE = 0.143; `FA`: median *κ*(*M*) = 15.2, 95th percentile 20.3, RMSE = 0.092). In Stage 2, orthogonality regularization (*α* = 5) reduced ambient non-orthogonality *I*_*P*_ */d* by 13–26× relative to unregularized flows (*α* = 0: `T1` 1.113, `FLAIR` 0.932, `FA` 0.671). Much of this reduction, however, only reverses non-orthogonality that an unregularized flow introduces. PCA of the autoencoder latent vectors, with no flow, was already far more orthogonal than such a flow (0.0704, 0.0827, and 0.0350). Relative to that reference, the copula flow lowered *I*_*P*_ */d* by a factor of 1.25 on `T1` and 1.26 on `FLAIR`, but was less orthogonal on `FA` (0.0523).

Joint training clearly helped the flows. Relative to decoupled flows, it raised top-1 retrieval from 89.9% to 100.0% (`T1 → FLAIR`) and from 79.7% to 98.6% (`T1 → FA`, difference 18.8 percentage points, 95% CI [10.1, 29.0]), and it improved imputation slightly in every direction. The no-flow model performed similarly to the copula flow in retrieval and imputation. Voxel PCA, a linear baseline, gave higher imputation PSNR in all three directions (by 0.27 to 1.18 dB), whereas the copula flow gave higher SSIM_3D_ on `T1` and `FLAIR` and lower brain-age error when `T1` was missing.

### 3.3 Medial Temporal Lobe Analysis in OASIS-3

#### 3.3.1 Manifold Embedding and Ambient Orthogonality

We next analyzed the 4, 766 bilateral MTL pairs in OASIS-3. Stage 1A reached a validation reconstruction *R*^2^ of 0.887 (RMSE = 0.099) on `T1_MTL` and 0.778 (RMSE = 0.101) on `T2_MTL`. The lower T2-w value is consistent with the mixture of T2-w acquisitions (Section 2.4). Stage 1B metrics were well conditioned (median *κ*(*M*) = 8.4 and 11.9).

Table 5 compares the flows with the no-flow model. Increasing *α* from 0 to 5 in the copula flow reduced *I*_*P*_ */d* by 27-fold on `T1_MTL` and 24-fold on `T2_MTL`. As in DLBS, the no-flow model was already far more orthogonal than an unregularized flow. Relative to it, the copula flow roughly halved non-orthogonality (1.9-fold on `T1_MTL`, 2.1-fold on `T2_MTL`) and aligned the contours more closely with the local singular vectors of the decoder (mean cosine similarity 0.69 vs. 0.53 and 0.64 vs. 0.51). With Gaussians refitted to the training latent vectors, the copula flow also gave a higher held-out log-likelihood than the no-flow model, by 0.058 nats/dim on `T1_MTL` and 0.071 on `T2_MTL` (means over three trainings), and its coordinates were closer to Gaussian (mean absolute excess kurtosis 0.36 vs. 1.10 and 0.32 vs. 0.51). Its density was overconfident, however. Its nominal 95% region contained 85% and 87% of the held-out images, compared with 93% and 90% without the flow.

**Table 5:** Effect of the Stage 2 flow in OASIS-3 MTL (*d* = 32, *α* = 5 for both flows; 712 held-out pairs, 182 participants). |*ρ*_age_| and |*ρ*_CDR_|: held-out Spearman correlation of the contour most associated with age or CDR in the training and validation data, with its stretch rank in parentheses. Alignment and top-5 overlap compare the contours with the local singular vectors of the decoder (Section 2.1.3). Log-likelihoods use each flow’s own unit-Gaussian marginal prior; the no-flow model uses a fitted Gaussian.

| View | Model | Test log *p*<sub>ℳ</sub>/*d* ↑ | *I<sub>P</sub>*/*d* ↓ | Alignment ↑ | Top-5 overlap ↑ | \|*ρ*<sub>age</sub>\| (Rank) | \|*ρ*<sub>CDR</sub>\| (Rank) |
|---|---|---|---|---|---|---|---|
| T1_MTL | No flow (latent PCA) | −2.970 | 0.0503 | 0.530 | 0.855 | 0.526 (#1) | 0.288 (#1) |
|  | Decoupled, *α* = 5 | −2.950 | 0.0253 | 0.724 | 0.827 | 0.550 (#2) | 0.286 (#2) |
|  | **Copula,** *α* = 5 | −2.963 | 0.0259 | 0.691 | 0.810 | 0.516 (#1) | 0.253 (#1) |
| T2_MTL | No flow (latent PCA) | −2.948 | 0.0635 | 0.514 | 0.779 | 0.404 (#2) | 0.240 (#2) |
|  | Decoupled, *α* = 5 | −2.897 | 0.0297 | 0.679 | 0.856 | 0.422 (#1) | 0.286 (#1) |
|  | **Copula,** *α* = 5 | −2.911 | 0.0296 | 0.640 | 0.853 | 0.486 (#2) | 0.302 (#2) |

#### 3.3.2 Reconstruction, Cross-Modal Imputation, and Coupling

Conditioning the joint Gaussian on clinical covariates yielded coupled T1-w/T2-w MTL templates (Figure 8). With age fixed at 71 years, moving from CDR = 0 to CDR = 1 produced expansion of the temporal horn cerebrospinal fluid (CSF) space and subtle hippocampal thinning in both views.

**Figure 8:**
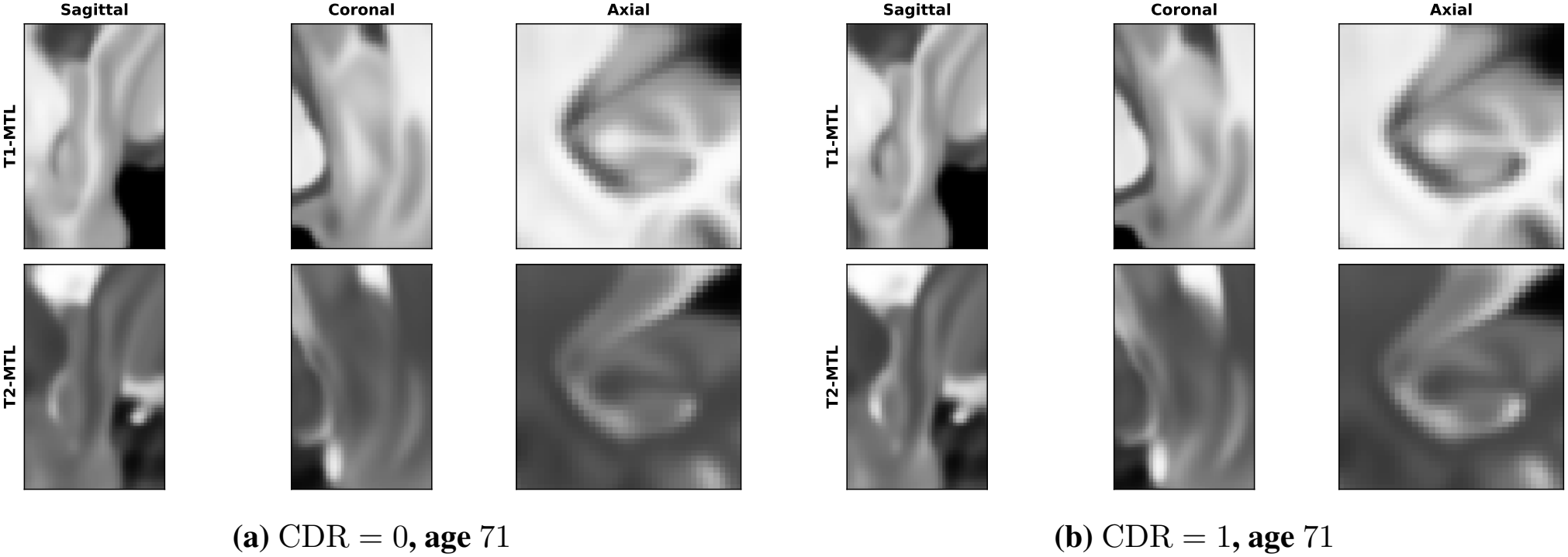
Clinically conditioned two-view OASIS-3 MTL templates decoded from the OAS conditional Gaussian at age 71 years for (a) CDR = 0 and (b) CDR = 1. The temporal horn is larger at CDR = 1 in both the T1-weighted and T2-weighted views.

Table 6 compares reconstruction and imputation in all 712 held-out pairs. At the same latent dimension, the autoencoder reconstructed images better than voxel PCA on every metric (SSIM_3D_ 0.657 vs. 0.612 on `T1_MTL` and 0.599 vs. 0.546 on `T2_MTL`). This advantage depended on the number of training images, in line with earlier studies in which linear models were strong baselines for brain images [82, 83]. We trained both on the same nested subsets of 100 to 1, 738 images and evaluated them on the same 712 held-out images. With 100 or 300 images, voxel PCA had the higher PSNR on both modalities, whereas the autoencoder did with 1, 000 or more. Both trends met criteria recorded before training. The estimated crossover was near 816 T1-w and 714 T2-w images. With 1, 738 images, the advantage on T1-w images increased from 0.38 dB at *d* = 32 to 0.66 dB at *d* = 128.

**Table 6:**
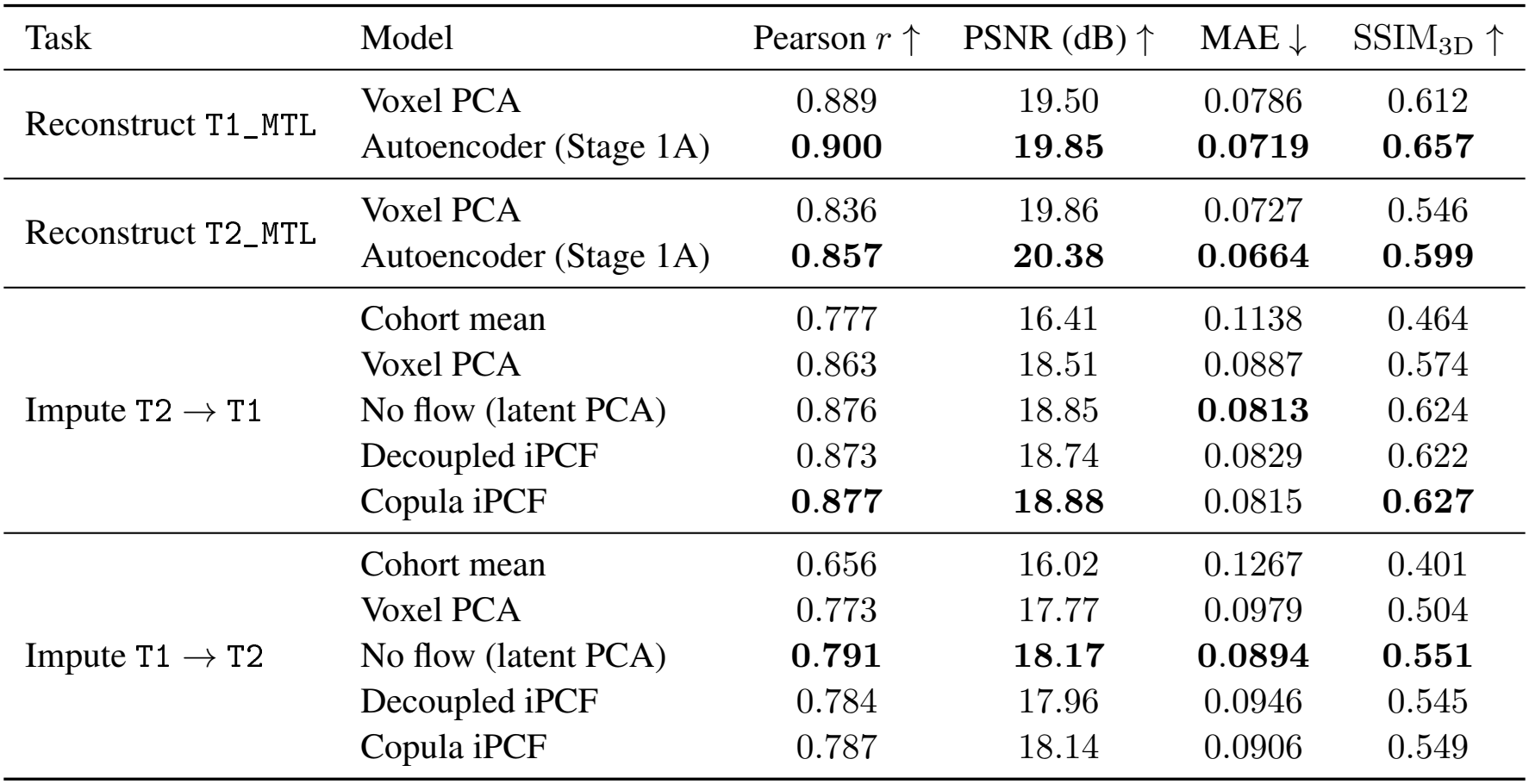
Reconstruction and cross-modal imputation in all held-out OASIS-3 pairs (*n* = 712, 182 participants), computed inside a common mask. All models use *d* = 32 per view. The three autoencoder-based models share the same decoder and therefore the same reconstructions. Bold marks the best value.

At full sample size, the advantage of the autoencoder carried over to imputation, where the copula flow exceeded voxel PCA by about 0.4 dB in both directions. Most of this gain, however, comes from the autoencoder rather than the flow. Overall, the copula flow and the no-flow model were nearly equivalent: for `T2 → T1` the flow was slightly better in SSIM_3D_ (difference 0.003, 95% CI [0.002, 0.004]) but not in PSNR, and for `T1 → T2` it was slightly worse in *r* (difference −0.003, [−0.007, 0.000]).

These averages conceal an effect of acquisition. Over three trainings, the copula flow improved `T1 → T2` imputation of 3D T2-w images by 0.21 dB, but it was worse by 1.15 dB in the 1.5 T sessions with a short echo time. After exclusion of the short-echo and mixed-echo sessions, it was slightly better than the no-flow model in both directions (0.17 and 0.07 dB). Training on 3D T2-w images only did not increase the advantage of the flow, so mixing acquisitions does not explain why the two models performed similarly.

Table 7 summarizes cross-modal coupling. Joint training again improved on decoupled flows, raising top-1 retrieval by 8.3 percentage points for `T2 → T1` (95% CI [5.8, 10.7]) and by 5.8 points for `T1 → T2` ([3.1, 8.4]). The no-flow model retrieved `T1` from `T2` more accurately than the copula flow (77.2% vs. 72.3%; difference 4.9 points, [1.7, 8.0]) and did not differ significantly in the other direction. Voxel PCA had the highest top-1 retrieval in both directions. It exceeded the copula flow by 6.7 points for `T2 → T1` ([3.0, 10.5]), but not significantly for `T1 → T2` (2.9, [−0.3, 6.1]). Standardizing its scores lowered its top-1 retrieval by 3.7 and 3.4 points but changed imputation PSNR by less than 0.01 dB. The copula flow with its own prior matched the joint log-likelihood of the no-flow model (difference −0.002 nats/dim, *p* = 0.73). It was higher only after an OAS Gaussian was refitted to its latent coordinates (difference 0.053, [0.042, 0.062]). These patterns held in all three trainings, but the size of some differences varied. The advantage of joint over separate training ranged from 6.4 to 8.6 points for `T2` → `T1` and from 5.6 to 9.4 points for `T1` → `T2`, and that of the no-flow model over the copula flow for `T2` → `T1` ranged from 0.7 to 8.3 points.

**Table 7:** Cross-modal coupling in held-out OASIS-3 pairs (*n* = 712, 182 participants). Joint log-likelihood is given with the prior used in training and after refitting an OAS Gaussian to the training and validation latents; it is not comparable for voxel PCA, which defines a different manifold. Retrieval ranks candidates by conditional Gaussian density. Top-5 CCA is the mean of the first five canonical correlations, fitted on the training and validation data and evaluated in held-out pairs. Bold marks the best value.

| Model | T1 / T2 *I<sub>P</sub>*/*d* ↓ | Joint log *p*<sub>ℳ</sub>/2*d*, own prior ↑ | Refitted ↑ | Top-5 CCA ↑ | Ret. T2→T1 Top-1 / Top-5 (%) ↑ | Ret. T1→T2 Top-1 / Top-5 (%) ↑ |
|---|---|---|---|---|---|---|
| Voxel PCA | 0 / 0 | – | – | 0.971 | **79.1** / 98.7 | **72.1** / 98.2 |
| No flow (latent PCA) | 0.0503 / 0.0635 | – | −2.661 | 0.977 | 77.2 / **99.6** | 70.6 / 98.0 |
| Decoupled iPCF | 0.0253 / 0.0297 | −2.924 | −2.649 | 0.972 | 64.0 / 97.2 | 63.3 / 97.1 |
| Copula iPCF | 0.0259 / 0.0296 | **−2.663** | **−2.609** | **0.981** | 72.3 / 99.0 | 69.1 / **98.6** |

Posterior intervals of the copula flow were close to nominal for single latent coordinates but too narrow jointly, and nominal 95% voxelwise intervals covered only 57% and 67% of the observed intensities. The voxelwise maps (Figure 9a) therefore understate total predictive error, because they omit the off-manifold residual.

**Figure 9:**
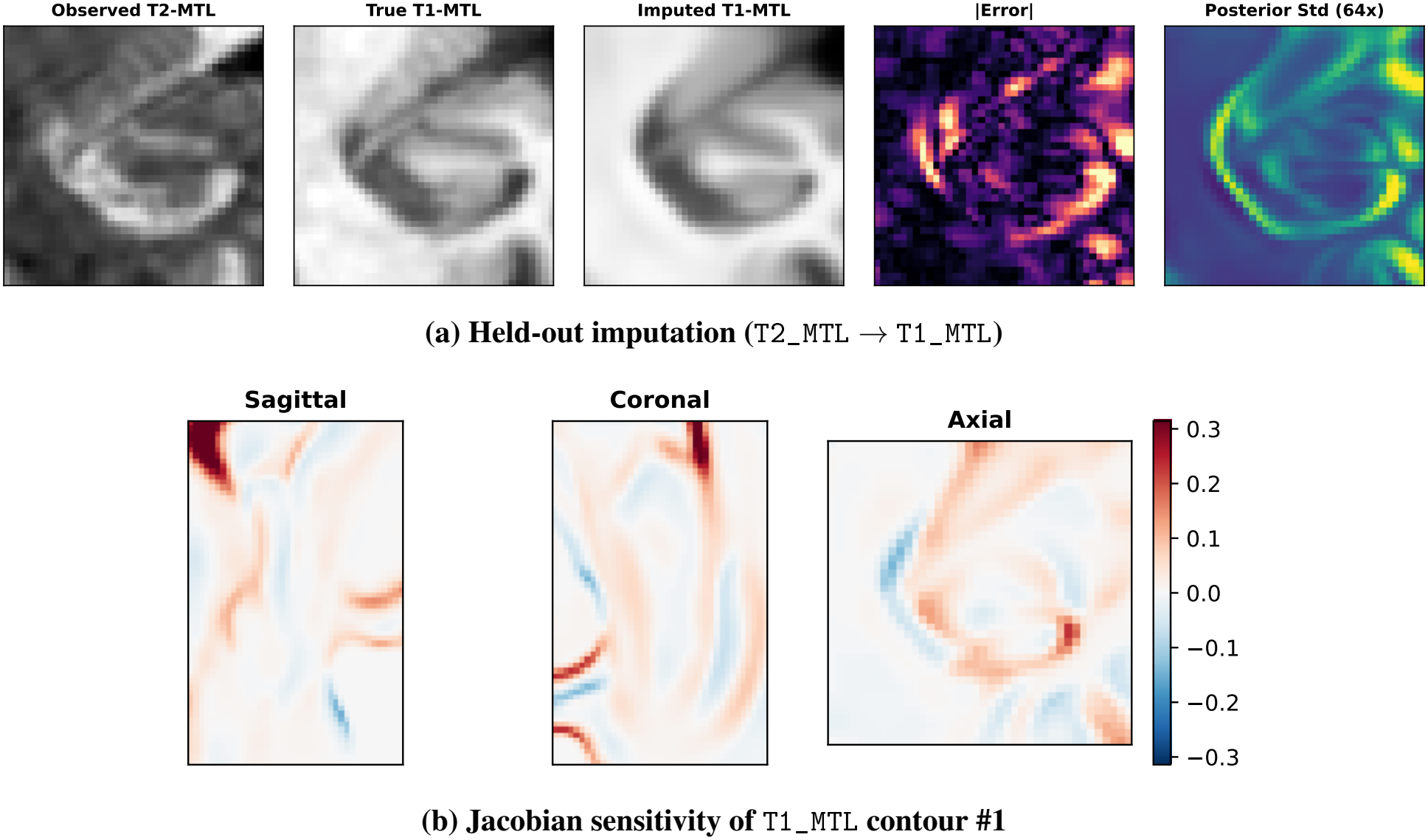
Imputation and contour sensitivity in OASIS-3 MTL (copula iPCF). (a) Conditional imputation of `T1_MTL` from an observed 3D `T2_MTL` scan of a held-out participant, with the absolute error and the voxelwise posterior standard deviation from 64 samples. The example is the pair with the median in-mask PSNR (19.2 dB) among the 476 held-out pairs with 3D T2-w acquisitions. The error and standard deviation maps have separate intensity scales. (b) Exact Jacobian sensitivity *∂F*_T1_*/∂z*_1_ of the leading contour, which is concentrated at CSF boundaries. Higher *z*_1_ corresponds to younger age (held-out *ρ*_age_ = −0.52), and red marks T1-w intensity that increases with *z*_1_.

#### 3.3.3 Principal Contours and Pullback Geodesics

Without clinical supervision, leading contours were associated with age and CDR in held-out participants (Table 8 and Figure 10). On `T1_MTL`, contour #1 (*ρ*_age_ = −0.52, *ρ*_CDR_ = −0.25) and contour #3 (*ρ*_age_ = −0.40, *ρ*_CDR_ = −0.32) both change the size of the CSF space around the hippocampus. On `T2_MTL`, contour #2 plays the same role (*ρ*_age_ = −0.49, *ρ*_CDR_ = −0.30), whereas contour #3 separates `acq-TSE` from 3D T2-w scans (AUC = 0.84) and is nearly unrelated to age and CDR. Finite traversals closely resembled the local Jacobian maps for most contours.

**Figure 10:**
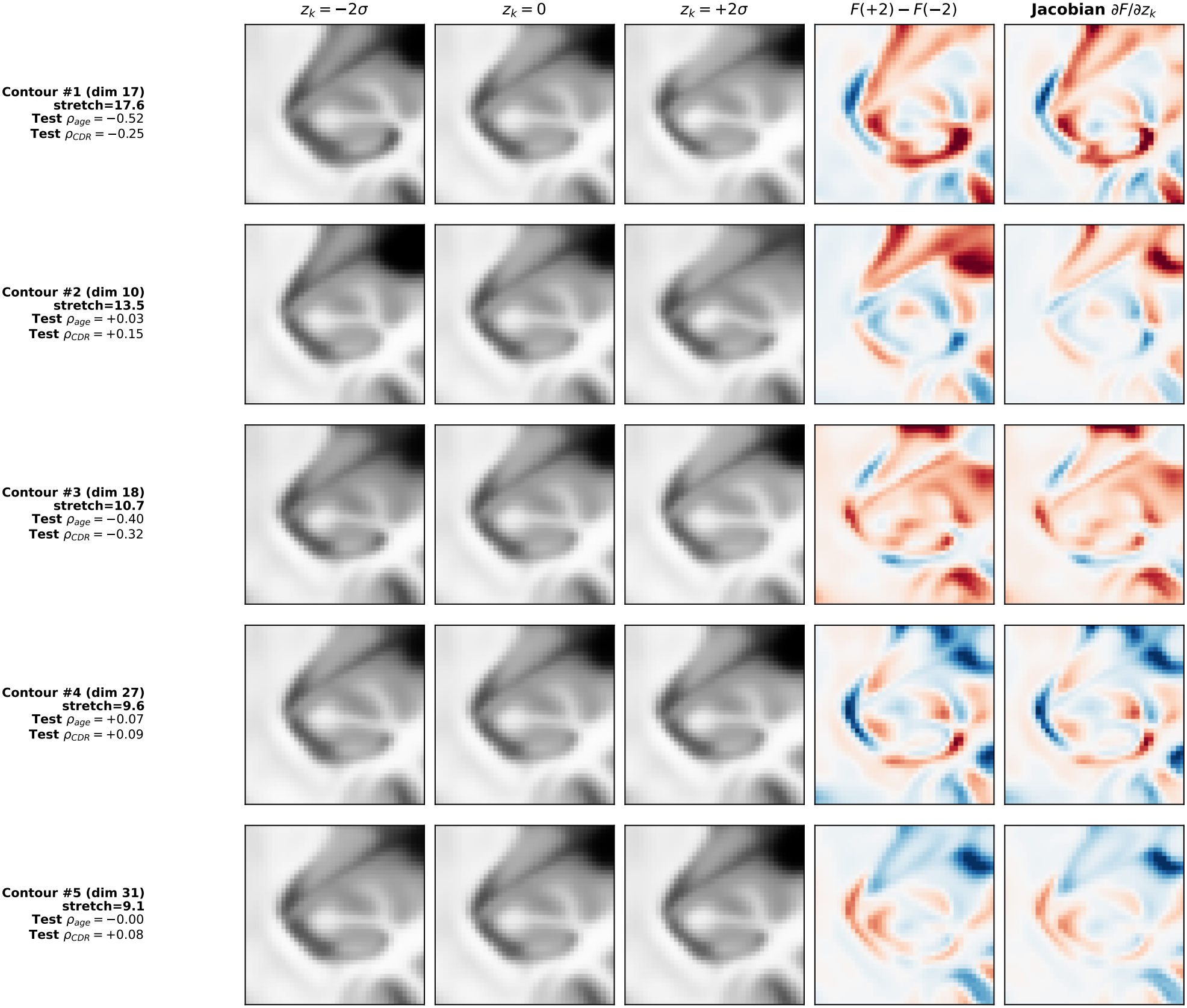
Top-5 stretch-ordered principal contours of `T1_MTL` (copula iPCF, *α* = 5, axial mid-slice). Each row shows decoded traversals at *z*_*k*_ *∈ {*−2*σ*, 0, +2*σ}*, the difference *F* (+2*σe*_*k*_) − *F* (−2*σe*_*k*_), and the exact Jacobian sensitivity *∂F/∂z*_*k*_. Correlations are from held-out participants. Contours #1 and #3 alter the CSF space around the hippocampus.

**Table 8:** Leading stretch-ordered contours of the copula iPCF in OASIS-3, evaluated in held-out test pairs only (*n* = 712, 182 participants). Values are Spearman correlations with participant-level bootstrap 95% confidence intervals for age and CDR. `acq-TSE` AUC: separation of `acq-TSE` from 3D T2-w scans.

| View | Rank (Dim) | Stretch | *ρ*<sub>age</sub> [95% CI] | *ρ*<sub>CDR</sub> [95% CI] | *ρ*<sub>CDR-SB</sub> | *ρ*<sub>MMSE</sub> | acq-TSE AUC |
|---|---|---|---|---|---|---|---|
| T1_MTL | **#1 (**dim 17**)** | 17.6 | −0.52 [−0.61, −0.41] | −0.25 [−0.37, −0.13] | −0.26 | +0.18 | – |
|  | #2 (dim 10) | 13.5 | +0.03 [−0.13, +0.19] | +0.15 [+0.02, +0.28] | +0.14 | −0.13 | – |
|  | **#3 (**dim 18**)** | 10.7 | −0.40 [−0.52, −0.27] | −0.32 [−0.43, −0.20] | −0.31 | +0.17 | – |
|  | #4 (dim 27) | 9.6 | +0.07 [−0.07, +0.22] | +0.09 [−0.03, +0.20] | +0.10 | −0.08 | – |
|  | #5 (dim 31) | 9.1 | 0.00 [−0.14, +0.15] | +0.08 [−0.05, +0.22] | +0.12 | −0.07 | – |
| T2_MTL | #1 (dim 8) | 16.1 | +0.05 [−0.10, +0.20] | −0.07 [−0.21, +0.07] | −0.05 | +0.07 | 0.50 |
|  | **#2 (**dim 5**)** | 14.6 | −0.49 [−0.58, −0.38] | −0.30 [−0.41, −0.18] | −0.29 | +0.21 | 0.51 |
|  | #3 (dim 13) | 11.4 | +0.05 [−0.06, +0.16] | +0.03 [−0.08, +0.14] | +0.01 | −0.04 | 0.84 |
|  | #4 (dim 6) | 10.0 | +0.02 [−0.11, +0.15] | −0.10 [−0.22, +0.04] | −0.08 | +0.05 | 0.70 |
|  | #5 (dim 18) | 9.1 | −0.14 [−0.28, +0.01] | −0.10 [−0.22, +0.03] | −0.09 | 0.00 | 0.56 |

The value of the flow for these associations differed by modality. On `T2_MTL`, the contour selected for age in the training and validation data was more strongly associated with age in test participants for the copula flow (|*ρ*| = 0.49) than for the no-flow model (0.40; difference 0.08, 95% CI [0.03, 0.14]), and the corresponding CDR association was also stronger (0.30 vs. 0.24; difference 0.06, [0.01, 0.11]). This advantage was not stable across trainings: the age difference was 0.08, 0.06, and 0.00, and the CDR difference was 0.06, 0.02, and 0.02. The associations themselves were present in every training, with |*ρ*_age_| of 0.52, 0.45, and 0.55 on `T1_MTL` and 0.49, 0.47, and 0.45 on `T2_MTL` for the copula flow. On `T1_MTL`, the two models did not differ significantly, and the first component of voxel PCA was more strongly associated with age (0.59) and CDR (0.34) than either.

Pullback geodesics were compared with alternative interpolation paths between 50 randomly drawn pairs of test participants (8 segments, 30 iterations per path). Relative to linear interpolation (LERP) of the autoencoder latent vectors, geodesics lowered median ambient energy by 3.5% on `T1_MTL` (95% CI [2.8, 4.7]) and 6.7% on `T2_MTL` ([6.0, 7.9]). The reductions were 6.5% and 10.4% relative to LERP in the flow coordinates *z*, and 24.1% and 30.6% relative to spherical interpolation (SLERP) in *z*. Energy was lower in all pairs for every comparison except one `T2_MTL` pair with linear interpolation of the latent vectors. Because the optimization starts from that linear path and retains the best iterate, the size of the reduction, rather than its direction, is informative. The geodesics depend only on the Stage 1A decoder and are identical with or without the flow.

#### 3.3.4 Clinical and Longitudinal Comparison With FreeSurfer

Within-participant stretch drift increased with time since the first scan, in all follow-ups (`T1_MTL` *ρ* = 0.50, `T2_MTL` *ρ* = 0.39; *n* = 2, 290 hemispheric follow-ups) and in held-out participants (*ρ* = 0.49 in both views; *n* = 348). Values were similar for the no-flow model and voxel PCA (*ρ* = 0.44–0.49 in held-out participants). In held-out pairs, the off-manifold residual *r*_⊥,T1_ was associated with age (*ρ* = 0.29) and CDR (*ρ* = 0.33). The residual of voxel PCA behaved similarly (*ρ* = 0.24 and 0.31), so this association is not specific to the learned manifold.

The residual was also larger outside the training data (median *r*_⊥,T1_: 0.083 in training, 0.098 in validation, and 0.097 in test participants), whereas it varied less across splits for voxel PCA (0.097, 0.101, and 0.101). Analyses that pool these groups can therefore be misleading, and we report clinical models separately for participants not used to train the autoencoder. We also added these measures to mixed-effects models of MMSE and CDR-SB that already contained FreeSurfer volumes. Stretch drift alone was not associated with CDR-SB in any group. The residual improved the models modestly when all participants were included, but not in validation and test participants. These data therefore do not establish that iPCF geometry adds clinical information beyond FreeSurfer volumetry in new participants, although the held-out samples were smaller.

Finally, Table 9 reports classification of CDR *>* 0 in held-out participants (*n* = 292 sessions, 164 participants, 58 positive sessions). `T1_MTL` latents with *r*_⊥_ gave an AUC of 0.849 for the copula flow, 0.857 for the no-flow model, and 0.816 for voxel PCA, compared with 0.836 for the FreeSurfer AD signature volume. Neither the copula flow (difference 0.013, 95% CI [−0.043, 0.072]) nor the no-flow model (0.021, [−0.037, 0.082]) differed significantly from FreeSurfer, and combining either with FreeSurfer did not improve significantly on FreeSurfer alone. The six-region thickness composite reached 0.808. Over the three trainings, the AUC ranged from 0.846 to 0.849 for the copula flow and from 0.846 to 0.857 for the no-flow model, and neither differed significantly from FreeSurfer in any training.

**Table 9.** Held-out CDR *>* 0 classification in OASIS-3 (*n* = 292 sessions, 164 participants). All models include age and ICV and were fitted on training and validation data only. AUCs are given with participant-level bootstrap 95% confidence intervals.

| Model | AUC | 95% CI |
|---|---|---|
| Covariates only | 0.695 | 0.607–0.778 |
| Voxel distance from cohort mean (T1) | 0.764 | 0.681–0.836 |
| FreeSurfer six-region thickness | 0.808 | 0.729–0.879 |
| FreeSurfer hippocampal volume | 0.823 | 0.748–0.889 |
| FreeSurfer AD signature volume | 0.836 | 0.767–0.896 |
| T1 latents + *r*<sub>⊥</sub> |  |  |
| Voxel PCA | 0.816 | 0.748–0.878 |
| No flow (latent PCA) | 0.857 | 0.793–0.913 |
| Decoupled iPCF | 0.850 | 0.783–0.909 |
| Copula iPCF | 0.849 | 0.781–0.909 |
| T1 latents only, observed → imputed from T2 |  |  |
| Voxel PCA | 0.779 → 0.802 |  |
| No flow (latent PCA) | 0.836 → 0.785 |  |
| Copula iPCF | 0.824 → 0.779 |  |
| FreeSurfer AD signature + T1 latents + *r*<sub>⊥</sub> |  |  |
| No flow (latent PCA) | 0.861 | 0.796–0.916 |
| Copula iPCF | 0.855 | 0.787–0.913 |

To test imputation of a missing modality, we kept the classifier trained on observed `T1_MTL` latents and replaced all T1 latents in test sessions with their conditional mean given T2. The AUC fell from 0.836 to 0.785 for the no-flow model (difference −0.052, 95% CI [−0.102, −0.004]) and from 0.824 to 0.779 for the copula flow (−0.044, [−0.093, 0.001]). The AUC fell in all three trainings, by 0.024 to 0.052 and 0.028 to 0.044, respectively, but the decrease was significant only for the no-flow model in the first. The imputed latents remained informative relative to age and ICV alone (0.695). Part of the decrease came from the short-echo and mixed-echo sessions: in the 265 remaining test sessions, with the classifiers unchanged, it was −0.020 ([−0.058, 0.014]) for the no-flow model and −0.017 ([−0.053, 0.015]) for the copula flow. This experiment is not T1-free, because ICV and crop placement were derived from the T1-w image. We therefore also tested a pipeline that used only T2-w input at test time, aligning each T2-w image to a T2-w template built from training and validation data, without ICV. Its AUC with age as the only covariate was 0.812 (0.736–0.879), compared with 0.823 for observed T1 latents (difference −0.011, [−0.047, 0.024]). This T2-w alignment uses image intensities, unlike the label-based alignment used elsewhere, and it clearly failed in 4 of 117 `acq-TSE` sessions and in one of 239 3D T2-w sessions, all of which were retained in the analysis.

## 4 Discussion

We presented a Riemannian multiview formulation of Deep Computational Anatomy that combines a learned image manifold, its exact pullback metric, and injective principal component flows coupled by a joint Gaussian prior. Separating the manifold, its metric, and the density avoids the memory cost of full-dimensional bijective flows and gives explicit image-space geometry. It also allowed us to ask what each component contributes, and the answer differs by component.

### The learned manifold and its metric

Whether a nonlinear manifold is worthwhile depended on the amount of data. In OASIS-3, voxel PCA reconstructed held-out images with higher PSNR when only a few hundred training images were available, and the autoencoder did so beyond roughly 700 to 800 images. The pattern was the same on T1-w and T2-w images, and the advantage grew as the latent dimension increased from 32 to 128. At full sample size it carried over to cross-modal imputation. The result in whole-brain DLBS, where voxel PCA had the higher PSNR and the autoencoder was better mainly in structural similarity on `T1` and `FLAIR`, is consistent with this pattern, because those models were trained on only 323 images. It does not prove that sample size is the cause, since the cohorts also differ in anatomy, modality, image size, and latent dimension. For the same reason, the crossover should not be read as a general threshold. It applies to 1.0 mm MTL images with training settings chosen for the full sample, and autoencoders regularized for small samples might cross earlier. The practical message is that a linear baseline fitted to the same images should always be reported, and that a compact nonlinear model becomes preferable when several hundred participants are available. The pullback metric yields geodesics with lower ambient energy than linear interpolation, by 3.5% on T1-w and 6.7% on T2-w MTL images. This modest gain is consistent with earlier evidence that learned image manifolds can be nearly flat [55]. The larger reductions relative to spherical interpolation (24% and 31%) indicate that spherical paths in a Gaussian latent space are poorly matched to image-space geometry here. These geometric operations require only the decoder and its metric, not the flow.

### The flow and the joint prior

Joint training with the block-whitened Gaussian copula prior consistently improved on flows trained separately for each view: it raised cross-modal retrieval in both cohorts and the joint likelihood in OASIS-3, and the OASIS-3 retrieval gain was reproduced in three independent trainings. When flows are used, they should therefore be trained jointly. Whether a flow is needed at all is a different question. PCA of the autoencoder latent vectors with a joint Gaussian, which has no Stage 2, matched or exceeded the copula flow in most retrieval, imputation, and classification comparisons. This is expected, because the flow changes the coordinates on the manifold but not the manifold itself.

The main benefit of the flow was in the axes. In held-out OASIS-3 participants, the image change between visits could be divided among the axes of iPCF with 24% to 34% less overlap than among those of the same autoencoder without a flow. This property matters when a change is to be described axis by axis, for example to report how much of it lies along a contour associated with age. Linear PCA has it by construction, but only on a flat manifold. The gain is relative, however: the axes of iPCF still overlapped, and attribution to a single axis remains approximate. The gain came from the flow and its orthogonality penalty rather than from the copula, and the copula model failed for some pairs of visits with different T2-w acquisitions. Changes that include a change of protocol should therefore not be attributed to individual axes. The analysis was limited to OASIS-3. The flow roughly halved ambient non-orthogonality there, but only by about 20% on DLBS `T1` and `FLAIR` and not at all on `FA`, so a smaller benefit is expected in DLBS.

The flow had two further advantages. It strengthened the association of a leading T2-w contour with age in two of three OASIS-3 trainings. It also improved imputation of 3D T2-w images slightly but consistently, although this advantage nearly disappeared when the models were trained on 3D images alone. Conversely, the flow was worse for 1.5 T scans with a short echo time, which made up 8% of the sessions and probably have proton-density rather than T2 contrast. The flow thus appears to favor the dominant contrasts in a mixed training set at the expense of a rare one. The 13- to 27-fold reductions in non-orthogonality relative to an unregularized flow should not be read as the benefit over a simpler model, because the unregularized flow itself creates most of the non-orthogonality.

These findings suggest a practical choice. If the goal is imputation, retrieval, or prediction, an autoencoder with a joint Gaussian over its principal components is a strong and simpler default. The flow is useful when the axes themselves are of interest, for example to divide an anatomical change among ordered nonlinear contours. Its density fitted held-out latent vectors better on average but was overconfident, so its probability regions should be recalibrated before they are used to identify atypical scans. For retrieval alone, even the linear baseline was sufficient: voxel PCA with a joint Gaussian matched or exceeded the copula flow in both cohorts, although it imputed images less accurately in OASIS-3. Retrieval results also depended on how latent coordinates were scaled. Cross-modal retrieval should therefore be scored with a measure that accounts for the conditional covariance rather than with raw latent distance, and the scaling should be reported.

### Unsupervised contours

In both cohorts, leading contours were associated with biological variables without supervision. In DLBS, the first contour was associated with sex and cranial scale in every view, and separate contours tracked adult aging. In OASIS-3, contours describing the CSF space around the hippocampus were associated with age and CDR in held-out participants, and a separate T2-w contour captured acquisition protocol. Such separation is not unique to the flow. The first two linear principal components also captured sex and age in DLBS, and voxel PCA gave the strongest single-component associations on OASIS-3 T1-w images. The leading DLBS contour may also largely reflect the brain outline shared by all views through the common T1-derived mask. The value of the contours is thus mainly descriptive: like linear components, they are ordered and can be decoded into images, but they can also follow nonlinear variation.

### Clinical and longitudinal results

Unsupervised T1-w latents with the off-manifold residual classified CDR *>* 0 in held-out participants with an AUC that did not differ significantly from FreeSurfer AD signature volume, with or without the flow. The confidence intervals are wide, so this does not establish equivalence. Replacing T1-w latents with values imputed from T2-w images lowered the AUC by 0.02 to 0.05 in the autoencoder-based models, depending on the training. The decrease was smaller, and not significant, when sessions with short or mixed echoes were excluded, so imputation from T2-w images is sensitive to their contrast. The off-manifold residual improved mixed-effects models that included FreeSurfer volumes only when participants used to train the autoencoder were included. It did not do so in validation and test participants, and stretch drift alone was not associated with CDR-SB. The residual is smaller for training images, and analyses that pool training and held-out participants can overstate its clinical value. We recommend that reconstruction-based measures be assessed only in participants not used for training, or with residuals obtained by cross-fitting.

In DLBS, 96.9% of Wave 3 participants shifted in the aging direction along the `T1` aging contour, a finding reproduced in held-out participants. The copula flow separated the two follow-up waves better than the simpler models did, but no method tracked elapsed time within a wave. The contours associated with sex and cranial scale also shifted significantly over time in all three views, so they should not be treated as invariant references. Re-identification of participants across nearly nine years was essentially perfect, showing that the latent coordinates retain individual anatomy.

### Limitations

First, although Stage 1B computes exact pullback metrics without Monte Carlo variance, its cost scales linearly with latent dimension and cohort size, which favors moderate dimensions (*d* ∈ [16, 64]). The complete framework was evaluated at one latent dimension per cohort (*d* = 64 in DLBS and *d* = 32 in OASIS-3). Reconstruction of OASIS-3 T1-w images improved at *d* = 64 and *d* = 128, but the effect of *d* on imputation, orthogonality, and contour associations is unknown. In addition, the learning curves for T1-w and T2-w images come from the same participants and are not independent replications. Second, DLBS models were trained only once, and the three OASIS-3 trainings are too few to characterize variability across initializations precisely; some small differences between models changed sign from one training to the next. Third, Stage 1A checkpoint selection monitors validation *R*^2^, which can peak earlier than the composite training objective; in OASIS-3 it peaked at epoch 30 of 160, so later epochs might have given sharper reconstructions. Fourth, most DLBS follow-up visits came from participants whose baseline scan contributed to training or validation, although the principal `T1` aging and re-identification results were reproduced in held-out participants. Changes in `FLAIR` slice thickness and diffusion protocol between waves also limit longitudinal interpretation of those views. Fifth, voxelwise posterior intervals exclude the off-manifold residual and under-cover observed intensities (nominal 95% intervals covered 57%–67%), so they should not be read as calibrated predictive intervals. Sixth, `FLAIR`, `FA`, and `acq-TSE` images were interpolated from anisotropic acquisitions, and the framework was not compared directly with full-dimensional LAMNr flows. In addition, the T2-w view of OASIS-3 included sessions with proton-density or mixed contrast (9%), which were identified only after training. They were excluded from sensitivity analyses of the test results but not from training, and the contour associations were not recomputed without them. Seventh, many comparisons were made without correction for multiple testing, so *p* values near 0.05 should be interpreted cautiously. Finally, generalization to other sites and scanners under a fixed reference geometry remains to be tested.

### Extensions

The same formulation applies to tabular data, either through a small autoencoder or directly when there are few variables, and tabular views can be coupled with images through the copula. An implementation is available in `ANTsTorch`, but we did not evaluate it here. Local Riemannian extensions, such as Riemannian independent component analysis [84], offer a complementary route to participant-specific factors.

## 5 Conclusion

We introduced a Riemannian multiview formulation of Deep Computational Anatomy in which injective principal component flows give the latent space of 3D autoencoders ordered, nearly orthogonal, nonlinear axes. Compared with principal components of the same latent space, the axes learned by the flow divided real change between the visits of held-out OASIS-3 participants with 24% to 34% less overlap and roughly halved non-orthogonality in image space. Training the flows jointly under a Gaussian copula improved cross-modal retrieval over training them separately. The benefit of the flow is therefore in describing how anatomy varies and changes. For imputation and retrieval, the learned manifold with a joint Gaussian was sufficient. The framework was applied to 951 whole-brain three-view visits from DLBS and 4, 766 paired medial temporal lobe images from OASIS-3 on 1.0 mm grids, and it also provides conditional templates, geodesics, and imputation. Open-source implementations in `ANTsNormalizingFlows` and `ANTsTorch` support reproducible multimodal computational anatomy.

## Data and Code Availability

All Riemannian iPCF and Deep Computational Anatomy primitives are openly available within the ANTsX ecosystem through `ANTsNormalizingFlows` (https://github.com/ANTsX/ANTsNormalizingFlows) and `ANTsTorch` (https://github.com/ANTsX/ANTsTorch), and all DLBS and OASIS-3 training, evaluation, and R mixed-effects comparison workflows are archived in the companion repository `RiemannianDCA` (https://github.com/ntustison/RiemannianDCA). The same repository contains supplementary analyses, tables, and figures.

Whole-brain three-view lifespan data are provided by the Dallas Lifespan Brain Study (DLBS) through OpenNeuro (`ds004856`) [57]. Imaging and clinical data from the Open Access Series of Imaging Studies (OASIS-3) are available through the OASIS project under its data-use agreement [58]. No new human-subject data were collected specifically for this study.

## Acknowledgments

Support for the research reported in this work includes funding from the Office of Naval Research (N00014-23-1-2317) and the National Institute of Biomedical Imaging and Bioengineering (R01-EB031722).

Data were provided in part by OASIS-3: Longitudinal Multimodal Neuroimaging: Principal Investigators: T. Benzinger, D. Marcus, J. Morris; NIH P30 AG066444, P50 AG00561, P30 NS09857781, P01 AG026276, P01 AG003991, R01 AG043434, UL1 TR000448, R01 EB009352.

## Declaration of generative AI and AI-assisted technologies in the manuscript preparation process

During the preparation of this manuscript, the authors used AI-assisted tools (specifically models from the Gemini and Claude families) to support software engineering, manuscript organization, language editing, and refinement of scientific exposition. The authors reviewed and verified all analyses, code, references, and scientific claims, and take full responsibility for the content of the published article.

